# Beyond additivity: a unified algebra and stability threshold for interacting pressures, from ecology to agriculture

**DOI:** 10.64898/2026.12.24.776685

**Authors:** Kleber C. Mundim, Bruna P. Mundim

## Abstract

Effects that act together, such as two pressures on a population or two nutrients on a crop, often do not simply add. The deformed sum *u* ⊕_*d*_ *v* = *u* + *v* + *d uv* describes such cases with one parameter, *d*, which measures the departure from additivity. We study it first in predator–prey models, where it combines competition among prey with predation. For any increasing competition pressure and any predator numerical response that changes sign once, we prove that coexistence is globally stable if *d >* −1. At *d* = −1, which coincides with Bliss independence, the system has a first integral, and all interior orbits are periodic when the predator can grow at the prey carrying capacity. If *d <* −1 the equilibrium is a repeller. When the deformation also changes predator production, global stability holds as long as the predator can invade prey at carrying capacity. Beyond that limit there can be bistability between coexistence and predator loss, with an explicit estimate of the basin of attraction. In synthetic data, *d* is recovered only when the design includes a prey-only culture or widely spread initial densities. In nine experimental predator–prey series, the deformed term did not detectably improve out-of-sample prediction, whereas predator interference did. The stability threshold belongs to these population models, but the rule of combination is more general. It holds exactly for other non-additive quantities, such as the Tsallis entropy (*d* = 1 − *q*) and the probabilities of independent events (*d* = −1). The same parameter deforms the exponential function that Aquilanti, Mundim and co-workers used to describe departures from the Arrhenius law. As an agricultural application we fitted it to five fertiliser trials. In three of them the joint effect of two nutrients clearly exceeded the sum of the separate effects. In lucerne it fell short of the sum, but that evidence rested on the two unfertilised plots. The parameter *d* organises the stability of this family of predator–prey models and offers a common language for non-additive effects, but measuring it requires experiments designed for that purpose.

## 1 Introduction

### 1.1 The question

Many effects are studied as if they were simply additive. Two pressures on a population, two stress factors in an ecosystem, or two nutrients supplied to an agricultural crop are measured individually, and their joint effect is compared against the sum of those values. When that sum fails to match the observed outcome, a rule is needed to indicate which direction the deviation takes and how large it is. This article examines one such rule. Its main findings concern predator–prey systems, where the rule determines whether coexistence is stable. A second part explores other contexts in which the rule applies, using it to analyse the response of agricultural crops to fertilisers.

We begin with the ecological case. The equations of Lotka (1920) and Volterra (1926) describe the prey by two terms that are added: its own growth and its loss to predators. When competition among prey is included, the usual practice is to add again. The per-capita growth rate becomes *α*(1 − *x*/*K* − *βy*/*α*), and the sum *x*/*K* + *βy*/*α* is the total pressure on the prey. Additivity is, however, a hypothesis. Poorly fed prey may be easier to catch, and the two pressures then reinforce each other. Prey in dense groups may be less vulnerable, and the pressures then partly offset each other.

A similar challenge arises in multiple-stressor research, where joint effects are tested against either an additive or a multiplicative null model (Schäfer and Piggott, 2018; Dey and Koops, 2021). The multiplicative null model traces back to Bliss (1939), who framed stressors as independent-acting agents whose survival probabilities combine multiplicatively. Likewise, the combined impacts of multiple predators are often evaluated against this type of expectation, with the resulting inference hinging on the predators’ functional responses and prey depletion (McCoy et al., 2012).

A compact way to move between these hypotheses is the deformed sum

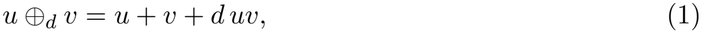

known from the algebra associated with non-extensive statistics (Tsallis, 1988; Borges, 2004). Its single parameter has a direct reading:

- *d* = 0 gives the usual sum;
- *d >* 0 represents reinforcement: the joint pressure exceeds the sum;
- *d <* 0 represents compensation: the joint pressure falls short of the sum;
- *d* = −1 gives 1 − (1 − *u*)(1 − *v*), the rule of Bliss independence.

The central question of this paper is how the stability of coexistence depends on *d*. The second is how far the same rule extends beyond ecology.

### 1.2 What this paper adds

Criteria for the global stability of Gause-type predator–prey systems have been known for decades (Hsu, 1978; Harrison, 1979; Cheng et al., 1982; Kuang, 1990; Liu, 2005). The Lyapunov function that we use belongs to that tradition, which includes the work of Goh (1977) on communities of many species. Our contributions are the following.

1. A theorem for the whole family in which competition and predation combine through Eq. (1). The sign of 1 + *d* decides between global stability, integrability and repulsion, whatever the shape of competition and the numerical response of the predator, within the hypotheses of Section 2.3.
2. The analysis of a model in which the deformation changes consumption and, for consistency, predator production as well. There, global stability can be lost before *d* = −1, through bistability.
3. An identification study with all parameters free, which shows which experimental designs allow *d* to be estimated and which do not.
4. A test on published experimental series, included also because its result is largely unfavourable to the deformed term.
5. A short account of where else the same rule holds, with an agricultural application. We show that it is the only polynomial rule in which a null effect changes nothing and the order of grouping is irrelevant, state when values of *d* can be compared, and fit the rule to five fertiliser trials.

### 1.3 Relation to our earlier preprint

This paper builds on our earlier, non-peer-reviewed preprint (Mundim and Mundim, 2026) without superseding it. Three components carry over from that study: the application of the deformed sum in population modelling; the prey equation in which competition and predation are combined via Eq. (1) (hereafter referred to as Model A); and the finding that the coexistence equilibrium of Model A is locally stable within the algebraic domain under consideration. Five contributions are novel to the present work: the global theorem for a general family, encompassing the critical threshold *d* = −1 and the region below it; Model B, where predator production scales with consumption, and its associated bistability; the identifiability analysis; the empirical test against nine predator–prey time series; and the section extending this framework to other fields, including fertiliser trials. The two papers share neither datasets nor figures. While the aforementioned preprint also suggested that the deformed term improved model fit in two out of four competition experiments, it yields no improvement in predictive performance here. Section 9.6 addresses this discrepancy.

### 1.4 Three levels of claim, and a guide to the paper

Throughout this paper, we distinguish between three tiers of inference. Our theorems and propositions hold rigorously for the model family as formulated, while the synthetic benchmarks pertain specifically to the simulated regimes. By contrast, our empirical analyses, covering two laboratory microcosms and five field trials, do not establish a universal value for *d*. Because the field trials lack population dynamics, they test only the combination rule itself rather than the dynamical theorems. In particular, the stability threshold at *d* = −1 is proved strictly for predator–prey systems and is not extrapolated to cropping systems.

The remainder of the paper is organised as follows. Section 2 introduces the model family. Section 3 establishes the general result and provides the intuition behind the threshold at *d* = −1. Sections 4 and 5 specialise this framework to two concrete models, accompanied by a worked example in Box 1. Sections 6 and 7 detail the numerical schemes and simulation results, respectively. Section 8 explores the same combination rule beyond ecology—including an application to fertiliser trials—and Section 9 discusses the broader implications. Readers primarily interested in ecological insights may wish to begin with Table 2, Box 1, and Sections 3.4, 7.2, 7.3, and 9, whereas those focused on agronomy can skip directly to Section 8.3. Lengthier proofs are relegated to Appendix A, Appendix B provides a glossary of terms, and Appendix C summarises the supplementary material.

## 2 Deformed composition of pressures

### 2.1 The operation and the value *d* = −1

The sum in Eq. (1) is commutative, has zero as its neutral element and satisfies

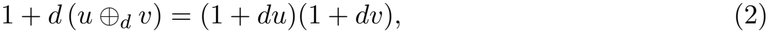

from which associativity follows. It corresponds to the *q*-sum with *q* = 1 − *d* (Borges, 2004). The same parameter defines the deformed exponential function exp_*d*_(*u*) = (1 + *du*)^1/*d*^, for 1 + *du >* 0, which tends to *e*^*u*^ as *d* → 0. By Eq. (2), exp_*d*_(*u* ⊕_*d*_ *v*) = exp_*d*_(*u*) exp_*d*_(*v*). The two theories are therefore linked: in both, *d* measures how far the joint effect of two contributions departs from simple addition. Aquilanti, Mundim et al. (2010) used this function to describe departures from the Arrhenius law in chemical and biophysical rate processes. We use only the polynomial form, which is valid for any dimensionless arguments. No thermodynamic hypothesis is made.

The departure from simple addition is not the same as the connection between *u* and *v*. How strongly they are connected is read from *d* − *d*_0_, where *d*_0_ is the value for independent effects. For quantities that add when independent, such as rates, *d*_0_ = 0. For probabilities, *d*_0_ = −1, and for the Tsallis entropy, *d*_0_ = 1 − *q* (Table 7). The first two values agree: if two independent rates *h*_1_ and *h*_2_, accumulated over the same period, add up, the corresponding probabilities 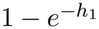 and 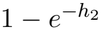 combine exactly with *d* = −1. For the pressures on the prey, both references are in use (Section 1.1), so we state the results in terms of *d* itself.

A simple property explains much of what follows. Consider the pressure that, on its own, stops growth, that is, *v* = 1. Combined with another pressure *u* it gives

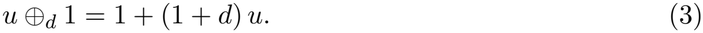

If *d >* −1, adding competition to a pressure already equal to 1 makes growth negative. If *d <* −1, it makes growth positive. Only for *d* = −1 is the value 1 absorbing: competition no longer matters at the point where predation stops growth.

### 2.2 What is not new dynamics

In the classical model, 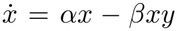 and 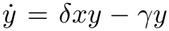, the product *xy* can be rewritten as (*x*⊕ _*d*_ *y* − *x* − *y*)/*d*, with *x* and *y* in dimensionless form. This substitution is an identity. The parameter cancels, the trajectories do not change and *d* cannot be estimated. The same holds for the aggregate balance 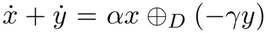, with *D* = (*β* − *δ*)/(*αγ*), which only regroups existing coefficients. The deformation has dynamical content only when it combines pressures that the original model added, as we do next.

### 2.3 General family

Let *x*(*t*) and *y*(*t*) be the densities of prey and predators, *α >* 0 the intrinsic growth rate of the prey, *β >* 0 the predation coefficient and *K >* 0 the carrying capacity. We consider

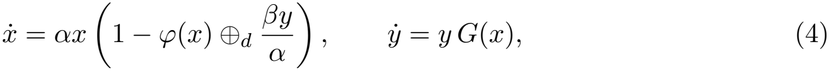

under two hypotheses:

(H1) *ϕ* is continuous on [0, *K*] and continuously differentiable on (0, *K*], *xϕ*(*x*) is continuously differentiable on [0, *K*], *ϕ*(0) = 0, *ϕ*(*K*) = 1 and *ϕ*′(*x*) *>* 0 on (0, *K*].

(H2) *G* is continuously differentiable on [0, *K*], *G*(0) *<* 0, and there is *a* ∈ (0, *K*) such that (*x* − *a*) *G*(*x*) *>* 0 for every *x* ∈ (0, *K*), *x* ≠ *a*.

In words, (H1) says that competition grows with prey density and stops growth at *K*. The logistic case is *ϕ* = *x*/*K*, and *ϕ* = (*x*/*K*)^*θ*^ with *θ >* 0 is also included. Hypothesis (H2) says that the predator declines when prey are scarcer than a density *a* and grows when they are more abundant.

Define

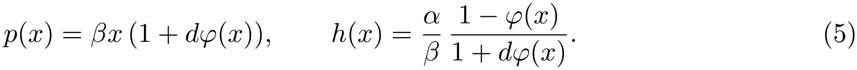

Here *p*(*x*) is the consumption per predator. The prey equation then factorises as

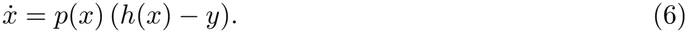

The curve *y* = *h*(*x*) is the prey nullcline: below it the prey increase, and above it they decrease. Its slope is

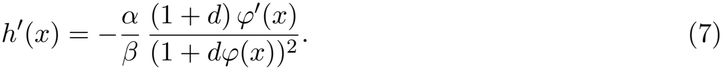

Where 1 + *dϕ >* 0, the nullcline falls if *d >* −1, is horizontal if *d* = −1 and rises if *d <* −1 (Fig. 1a). The sign does not depend on the shape of *ϕ*. The coexistence equilibrium is *E* = (*a, b*), with *b* = *h*(*a*).

**Figure 1:**
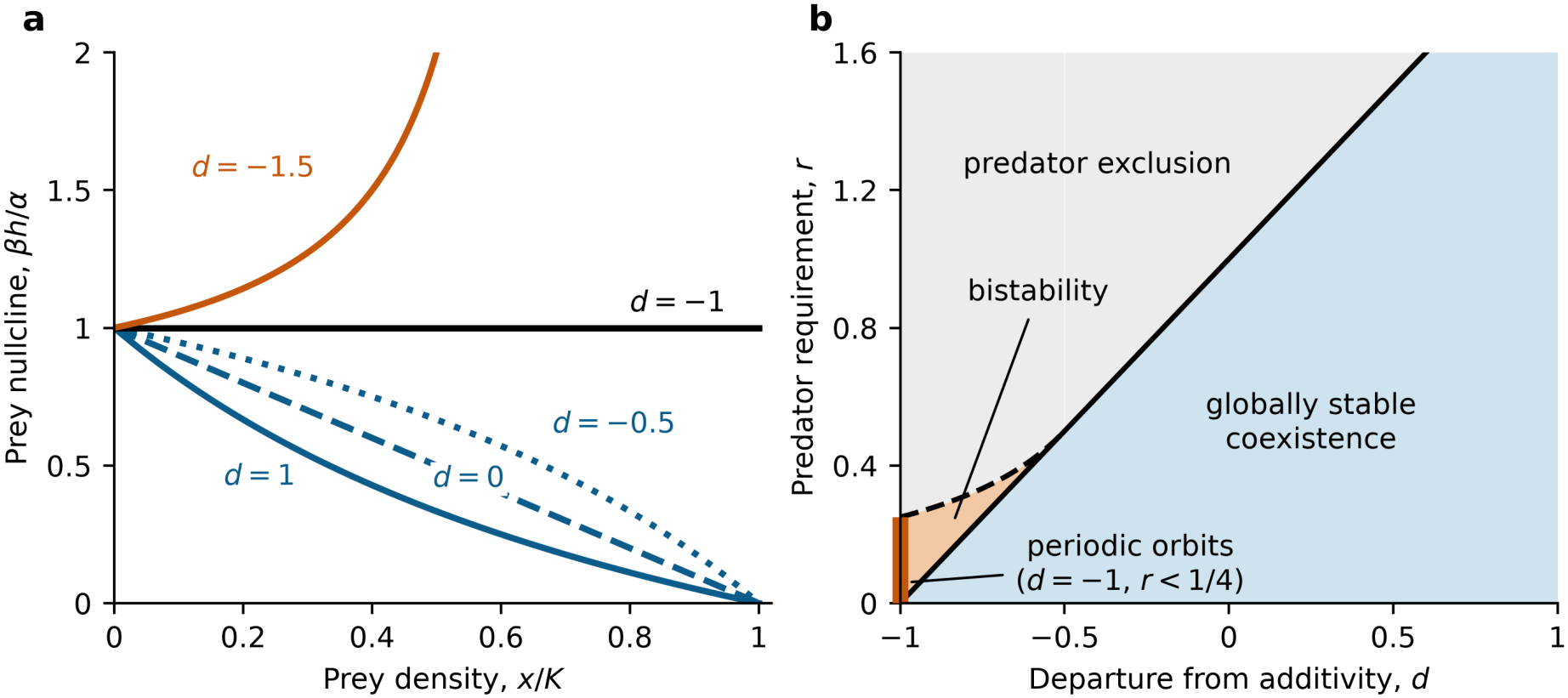
The sign of 1+*d* determines the slope of the prey nullcline. (a) Nullclines for *ϕ* = *x*/*K*. With *d* = −1 the nullcline is horizontal. With *d* = −1.5 it exists with positive consumption only up to *x*_*c*_ = *K*/1.5. (b) Regimes of Model B. Solid line: invasion limit *r* = 1 + *d*. Dashed line: *r* = −1/(4*d*), where the two coexistence equilibria merge. Orange strip at *d* = −1: periodic orbits in part of the domain.

### 2.4 Two specific models

With *ϕ* = *x*/*K*, two cases of Eq. (4) are of direct ecological interest.

**Model A**. The deformation acts only on the prey, and the predator keeps its linear response,

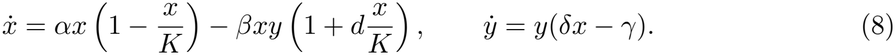

This is the formulation proposed in our preprint (Mundim and Mundim, 2026). It describes net effects on the prey that do not pass through ingestion, such as stress or compensatory growth.

**Model B**. The deformation changes ingestion, and predator production follows consumption,

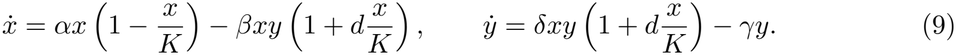

If *x* and *y* are biomasses in the same unit, *e* = *δ*/*β* is the conversion efficiency. Model B preserves the relation between consumption and production for every *d*. Model A does not when *d <* 0: the ratio of predator production to prey loss is *e*/(1 + *dx*/*K*), which exceeds 1 when *dx*/*K < e* −1. For this reason we treat Model B as the main model for consumption data, and use Model A as a reference case in which the general theorem applies without further restrictions.

In both models we use *r* = *γ*/(*δK*). It is the minimum prey density at which the predator grows when *d* = 0, as a fraction of *K*. A predator with small *r* is undemanding, and one with large *r* needs abundant prey. Table 1 collects the symbols.

**Table 1:**
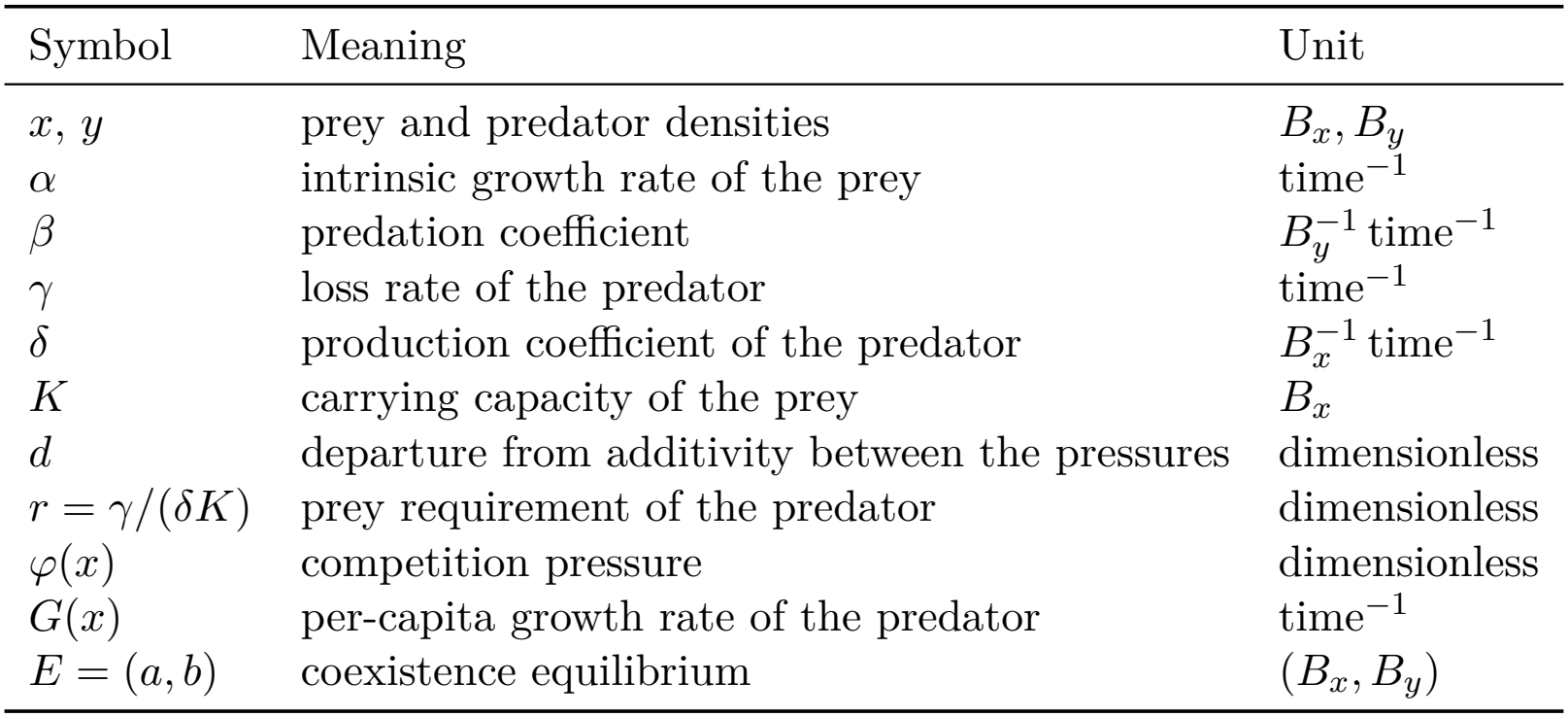
Main symbols. *B*_*x*_ and *B*_*y*_ are the units of prey and predator density.

| Symbol | Meaning | Unit |
|---|---|---|
| *x*, *y* | prey and predator densities | *B<sub>x</sub>*, *B<sub>y</sub>* |
| *α* | intrinsic growth rate of the prey | time<sup>−1</sup> |
| *β* | predation coefficient | *B<sub>y</sub>*<sup>−1</sup> time<sup>−1</sup> |
| *γ* | loss rate of the predator | time<sup>−1</sup> |
| *δ* | production coefficient of the predator | *B<sub>x</sub>*<sup>−1</sup> time<sup>−1</sup> |
| *K* | carrying capacity of the prey | *B<sub>x</sub>* |
| *d* | departure from additivity between the pressures | dimensionless |
| *r* = *γ*/(*δK*) | prey requirement of the predator | dimensionless |
| *φ*(*x*) | competition pressure | dimensionless |
| *G*(*x*) | per-capita growth rate of the predator | time<sup>−1</sup> |
| *E* = (*a*, *b*) | coexistence equilibrium | (*B<sub>x</sub>*, *B<sub>y</sub>*) |

## 3 General result

### 3.1 A Lyapunov function

A Lyapunov function plays the part of an energy: if it always decreases along solutions, they settle at its minimum. For *d* and *x* such that 1 + *dϕ >* 0 between *a* and *x*, let

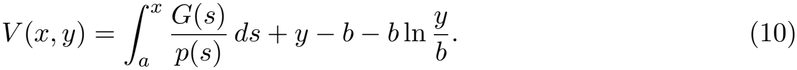

Along the solutions of Eq. (4), using Eq. (6),

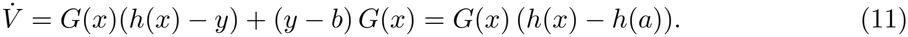

The terms in *y* cancel, and the derivative depends only on *x*. By (H2), *G* has the sign of *x* − *a*. By Eq. (7), *h*(*x*) − *h*(*a*) has the sign of −(1 + *d*)(*x* − *a*). For *x* ≠ *a* the sign of 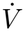 is therefore that of −(1 + *d*): the “energy” falls if *d >* −1, is conserved if *d* = −1 and rises if *d <* −1.

### 3.2 Theorem 1

Let Ω = {0 *< x* ≤ *K, y >* 0} and Ω^*◦*^ = {0 *< x < K, y >* 0}. For *d <* −1, let *x*_*c*_ be the density at which the computed consumption vanishes, *ϕ*(*x*_*c*_) = −1/*d*, and let *R* = {0 *< x < x*_*c*_, *y >* 0}.

#### Theorem 1.

*Under (H1) and (H2):*

i. *If d >* −1, Ω *is positively invariant and E is globally asymptotically stable in* Ω.
ii. *If d* = −1, *V is a first integral in* Ω^*◦*^. *If, in addition, G*(*K*) *>* 0, *every non-stationary orbit in* Ω^*◦*^ *is periodic and encloses E*.
iii. *If* − 1/*ϕ*(*a*) *< d <* − 1 *and G >* 0 *on* (*a, x*_*c*_], *then E* ∈ *R is a repeller, there is no periodic orbit in R, and every non-stationary solution that starts in R either leaves R in finite time through x* = *x*_*c*_ *or satisfies* (*x, y*) → (*x*_*c*_, ∞).

Table 2 restates the three regimes in ecological terms, and Fig. 2 illustrates them in Model A.

**Table 2:** The three regimes of Theorem 1.

| Value of *d* | Prey nullcline | Behaviour | Ecological reading |
|---|---|---|---|
| *d* > −1 | falls | every solution tends to coexis-tence | competition damps the oscilla-tions |
| *d* = −1 | horizontal | closed orbits, if *G*(*K*) > 0 | the pressures act indepen-dently and damping vanishes |
| *d* < −1 | rises | solutions move away from equi-librium | outside the domain of the model at high prey density, where consumption would be negative |

**Figure 2:**
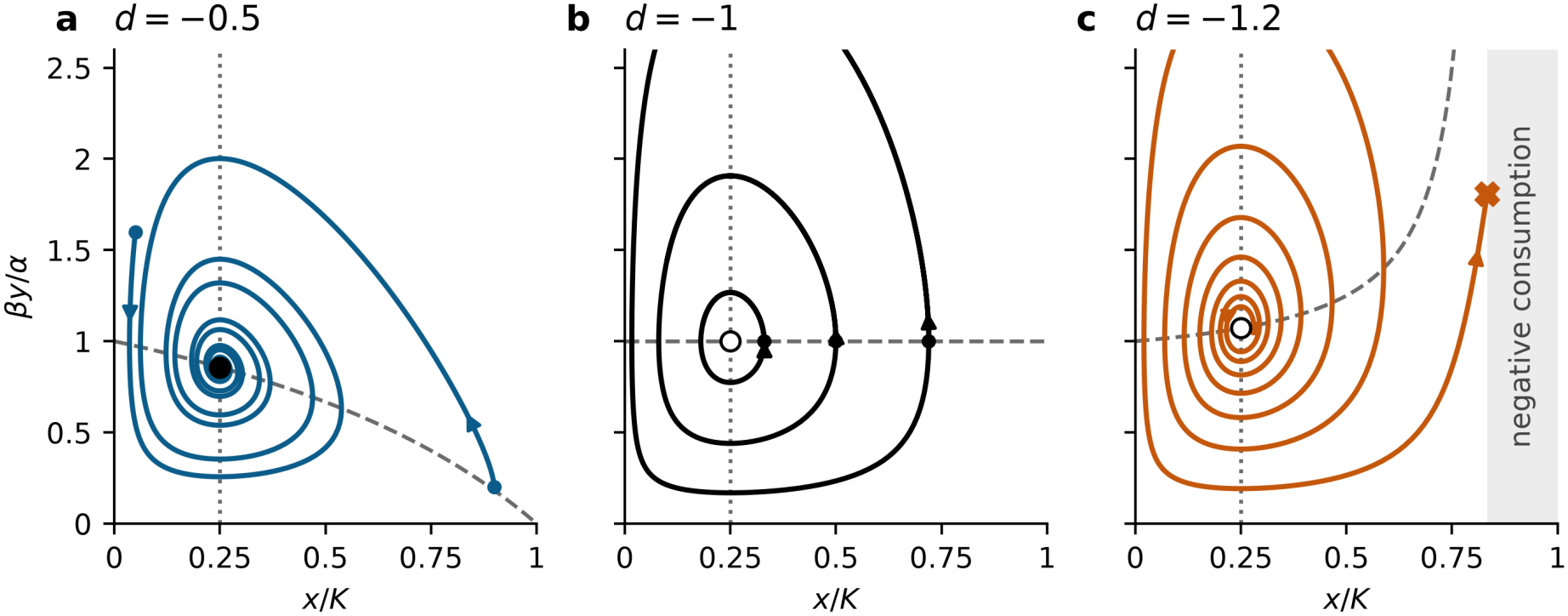
Phase portraits of Model A with *r* = 0.25 and *δK*/*α* = 2. Dashed lines: prey nullcline. Dotted lines: predator nullcline. Small dots: initial conditions. (a) Convergence to equilibrium. (b) Periodic orbits. (c) Departure from equilibrium up to *x* = *x*_*c*_ (cross), beyond which the computed consumption would be negative.

*Proof of (i)*. The axes are invariant. For *d >* −1 and 0 ≤ *ϕ* ≤ 1 we have 1 + *dϕ >* 0, and at *x* = *K*, 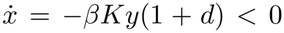. Hence Ω is positively invariant and, since *G* is bounded on [0, *K*], solutions exist for all *t* ≥ 0. The integral in Eq. (10) is positive for *x* ≠ *a*. As *x* → 0^+^ the integrand behaves as *G*(0)/(*βs*) with *G*(0) *<* 0, and the integral diverges to +∞. The part in *y* diverges as *y* → 0^+^ and as *y* → ∞. The sets {*V* ≤ *c*} are therefore compact in Ω, and *V* has a strict minimum at *E*. By Eq. (11), 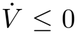, with equality at *x* = *a* and, if *G*(*K*) = 0, also at *x* = *K*. No solution remains at *x* = *K*, and remaining at *x* = *a* requires *y* = *b*. The invariance principle of LaSalle (1960) gives the conclusion.

*Proof of (ii)*. For 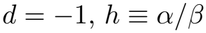 and 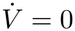. If *G*(*K*) *>* 0, since 1 − *ϕ*(*s*) vanishes linearly at *s* = *K*, the integral 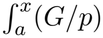 *ds* also diverges as *x* → *K*^*−*^. Thus *V* tends to +∞ on the whole boundary of Ω^*◦*^ and at infinity. The two parts of *V* are strictly monotonic on each side of their minima, at *x* = *a* and *y* = *b*. Each level *V* = *c >* 0 is then a simple closed curve around *E*, compact and free of equilibria, and hence a periodic orbit.

The proof of (iii) is in Appendix A. The final alternative in (iii) cannot simply be dropped, because the argument does not exclude an exceptional orbit that approaches the line *x* = *x*_*c*_ with *y* → ∞.

Item (iii) is a mathematical statement and not an ecological one. Beyond *x*_*c*_ the computed consumption is negative, and predators would add prey. In Model A this leads to blow-up in finite time (Appendix A, Proposition A1). The value *d* = −1 is thus also the lowest for which consumption remains non-negative over the whole interval 0≤ *x*≤ *K*. We include this region to characterise the boundary. It shows that the threshold separates two opposite behaviours, and it marks where a saturating response has to replace the present one if *d <*−1 is to have a biological meaning (Section 9.3).

### 3.3 Consequences

#### Corollary 1

(no cycles). *Under (H1), if d >*−1 *there is no periodic orbit in* Ω, *and if d <* −1 *there is no periodic orbit in R, for any continuously differentiable G*.

Indeed, with the Dulac factor 1/(*p*(*x*)*y*) the divergence of the field is *h*′(*x*)/*y*, which has constant sign. The corollary does not need (H2) and will be used for Model B.

#### Corollary 2

(integrable case). *If d* = −1 *and G*(*K*) *>* 0, *then with* 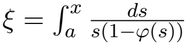 *and η* = ln *y the system is Hamiltonian*,

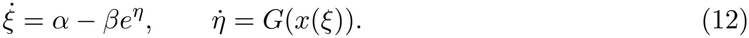

*On any periodic orbit the time averages are* ⟨ *y* ⟩ = *α*/*β and* ⟨*G*(*x*) ⟩ = 0. If *G*′ (*a*) *>* 0, *the period of small orbits tends to* 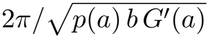.

The averages follow from integrating 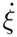 and 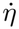 over one period, since *ξ* and *η* return to their initial values.

#### Theorem 2

(predator exclusion). *Under (H1), if d >* −1, *G is continuously differentiable on* [0, *K*], *G*(0) *<* 0 *and G <* 0 *on* (0, *K*), *then every solution in* Ω *tends to* (*K*, 0).

*Proof*. Since 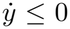, *y*(*t*) decreases to a limit *y*_*∞*_ ≥ 0. If *y*_*∞*_ *>* 0, then 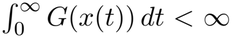 and, as *G*(*x*(*t*)) is uniformly continuous, *G*(*x*(*t*)) → 0. This requires *x* → *K* with *G*(*K*) = 0. In that case 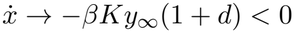, which is impossible. Hence *y* → 0. Let *ε* ∈ (0, 1). For all large *t*, 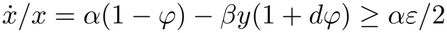 whenever *ϕ*(*x*) ≤ 1 − *ε*. The solution therefore enters the region *ϕ*(*x*) *>* 1 − *ε* and stays there. As *ε* is arbitrary, *x* → *K*.

### 3.4 Why the threshold is at −1

The rule in Eq. (3) gives the reason. At *d* = −1 the per-capita growth rate of the prey factorises,

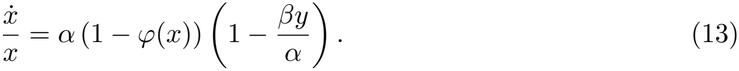

The two pressures act as independent filters. The first factor, competition, is never negative, so the predator alone controls the sign of prey growth. At equilibrium the predation pressure equals exactly 1, and the brake that competition applies to oscillations disappears. For *d >* −1 the brake exists, and for *d <* −1 it is reversed.

The argument extends locally to other rules of composition. If 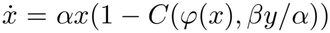 with *C*(*u, v*) differentiable, the trace of the Jacobian matrix at *E* is −*αaϕ*′(*a*) *∂*_*u*_*C*(*ϕ*(*a*), *w*), where *w* = *βb*/*α*. Competition stabilises if it raises the joint pressure at equilibrium, and is neutral if 1 is absorbing for *C*.

## 4 Model B: the deformation changes consumption and production

### 4.1 Equilibria

In Eq. (9), *G*(*x*) = *δx*(1 + *dx*/*K*) − *γ*. With *u* = *x*/*K* and *q*(*u*) = *u*(1 + *du*) we have *G* = *δK* (*q*(*u*) − *r*), and the coexistence equilibria satisfy

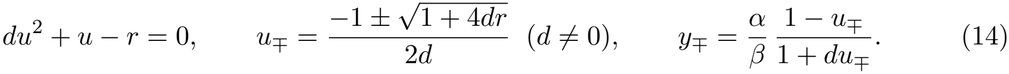

The root *u*_*−*_, with the positive sign before the radical, tends to *r* as *d* →0. At an equilibrium with fraction *u*, the Jacobian matrix *J* has

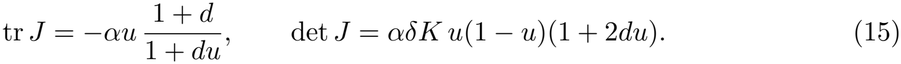

The trace changes sign at *d* = −1, as in the general case. The determinant is negative on the decreasing branch of *q*, where 1 + 2*du <* 0, and the equilibrium there is a saddle. The predator invades prey at *x* = *K* if and only if *G*(*K*) *>* 0, that is, *r <* 1 + *d*.

### 4.2 Global stability, bistability and exclusion

#### Domain

In this section every global statement refers to Ω = {0 *< x*≤ *K, y >* 0}, the set defined in Section 3.2. By Theorem 1(i), which uses only *d >* −1 for this purpose, solutions that start in Ω remain there and exist for all *t*≥ 0. An equilibrium is globally asymptotically stable in Ω if it is stable in the sense of Lyapunov and attracts every solution that starts in Ω. The axes are not part of Ω: without predators *x*→ *K*, and without prey *y* →0, so no coexistence equilibrium can attract them. The line *x* = *K* with *y >* 0 is part of Ω, and solutions cross it only inwards. Starting with more prey than *K* changes little. If consumption is positive there (1 + *dx*/*K >* 0), the solution either enters Ω in finite time or tends to (*K*, 0), and if *r <* 1 + *d* it always enters Ω (Appendix A).

##### Theorem 3.

*In Model B with d >* −1 *and r >* 0, *for solutions that start in* Ω:

i. *If* 0 *< r <* 1 + *d, or if r* = 1 + *d and d <* −1/2, *there is a single coexistence equilibrium E*_*−*_, *globally asymptotically stable in* Ω.
ii. *If* −1 *< d <* −1/2 *and* 1 + *d < r <* −1/(4*d*), *there are two coexistence equilibria. E*_*−*_ *and* (*K*, 0) *are asymptotically stable and E*_+_ *is a saddle. Every solution in* Ω *converges to one of these three points, and the stable manifold of E*_+_, *which has zero area, is the common boundary in* Ω *of the two basins of attraction*.
iii. *If r* ≥ 1 + *d with d* ≥ −1/2, *or r >* −1/(4*d*) *with d <* −1/2, *every solution in* Ω *tends to* (*K*, 0).
iv. *If r* = −1/(4*d*) *with* −1 *< d <* −1/2, *there is a single coexistence equilibrium E*^*\**^ = (*x*^*\**^, *y*^*\**^), *with x*^*\**^ = −*K*/(2*d*) *and y*^*\**^ = *α*(1+2*d*)/(*βd*). *Every solution in* Ω *tends to E*^*\**^ *or to* (*K*, 0), *and those that start with y < y*^*\**^ *tend to* (*K*, 0). *Hence E*^*\**^ *is not stable*.

The four items cover all values *d >* −1 and *r >* 0. The boundaries between them are local bifurcations, which Proposition A2 (Appendix A) proves to be non-degenerate. At *r* = −1/(4*d*) with −1 *< d <*−1/2, *E*_*−*_ and *E*_+_ merge and disappear in a saddle-node bifurcation. At *r* = 1 + *d* with *d* ≠ −1/2, a coexistence equilibrium crosses (*K*, 0) and exchanges stability with it in a transcritical bifurcation. This equilibrium is *E*_*−*_ if *d >* −1/2 and *E*_+_ if *d <*−1/2. The two curves meet at *d* = −1/2, *r* = 1/2, where both non-degeneracy conditions fail. At that point item (iii) still gives the global behaviour, but we do not study the bifurcation.

*Proof*.

i. We have *q*(0) = 0 *< r* and *q*(1) = 1 + *d* ≥*r*. If *d*≥ −1/2, *q* is strictly increasing on [0, 1]. If −1 *< d <* −1/2, *q* is concave, *q* −*r* is negative at *u* = 0 and non-negative at *u* = 1, and if *r* = 1 + *d* then *q* reaches *u* = 1 while decreasing. In both cases *q* −*r* changes sign once on (0, 1), from negative to positive. (H2) therefore holds with *a* = *x*_*−*_ and *b* = *y*_*−*_, and Theorem 1(i) applies. In detail, *p*(*x*) *>* 0 on (0, *K*], so *V* in Eq. (10) is finite and continuous on Ω, including the line *x* = *K*. It has a strict minimum at *E*_*−*_ and tends to infinity as *x* → 0, *y* → 0 or *y* → ∞. Its sublevel sets are thus compact in Ω and, as 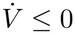 by Eq. (11), positively invariant, which gives stability in the sense of Lyapunov. The derivative vanishes only on *x* = *x*_*−*_ and, if *r* = 1 + *d*, on *x* = *K*. On *x* = *K*, 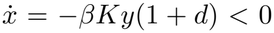 and the solution leaves at once. On *x* = *x*_*−*_, only *E*_*−*_ remains. By LaSalle’s principle every solution in Ω tends to *E*_*−*_.
ii. The two roots in Eq. (14) lie in (0, 1), and their classification follows from Eq. (15) and from *r >* 1 + *d*: 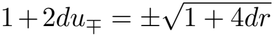, so that *E*_*−*_ has positive determinant and negative trace, and *E*_+_ has negative determinant. The eigenvalues at (*K*, 0) are −*α* and *δK*(1 + *d*− *r*) *<* 0. Solutions are bounded since, with *e* = *δ*/*β*,

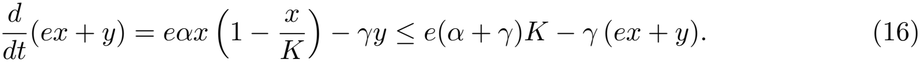 The rest of the proof has two steps, given in full in Appendix A. Convergence: a solution whose limit set meets the boundary of Ω tends to (*K*, 0). Any other limit set lies where 0 *< x < K* and *y >* 0. There the Dulac factor of Corollary 1 is regular and excludes periodic orbits and homoclinic loops, and by the Poincaré–Bendixson theorem the limit is *E*_*−*_ or *E*_+_. Separation: one branch of the unstable manifold of *E*_+_ tends to (*K*, 0) and the other to *E*_*−*_. For this reason solutions that start on opposite sides of the stable manifold have different fates.
iii. *q < r* on (0, 1), and Theorem 2 applies.
iv. Here *q*(*u*) −*r* = *d* (*u* − *u*^*\**^)^2^ ≤ 0 with *u*^*\**^ = −1/(2*d*), so *y* never increases and has a limit *y*_*∞*_ ≥0. If *y*_*∞*_ = 0, then *x*→ *K* as in Theorem 2. If *y*_*∞*_ *>* 0, then *G*(*x*(*t*)) → 0, also as in Theorem 2, so *x*→ *x*^*\**^. The limit must be an equilibrium, and *y*_*∞*_ = *h*(*x*^*\**^) = *y*^*\**^. A solution that starts with *y < y*^*\**^ cannot reach this value and tends to (*K*, 0). Such initial states exist arbitrarily close to *E*^*\**^, which is not stable.

Theorem 3 decouples two thresholds that coincide in Model A. Global stability of the coexistence equilibrium is lost at *d* = *r* − 1. For *r <* 1/2, however, the equilibrium *E*_*−*_ retains local stability below this boundary—extending down to *d* = −1 when *r* ≤ 1/4, or until it collides with *E*_+_ and vanishes in a saddle-node bifurcation at *d* = −1/(4*r*) when 1/4 *< r <* 1/2. Within this parameter regime, small predator introductions fail to establish: the prey rapidly approach their carrying capacity *K* before the predator population can build up, precluding invasion. Nonetheless, coexistence is still reached from other initial conditions. This phenomenon mirrors classical models of group defence, where the functional response declines at high prey densities (Freedman and Wolkowicz, 1986; Ruan and Xiao, 2001; Zhu et al., 2002). Here, however, it emerges from a single parameter and yields closed-form bifurcation boundaries in the (*d, r*) plane (Fig. 1b).

##### Proposition 1

(guaranteed basin). *Under the conditions of Theorem 3(ii), let V be the function of Eq*. (10) *with a* = *x*_*−*_ *and b* = *y*_*−*_. *The set*

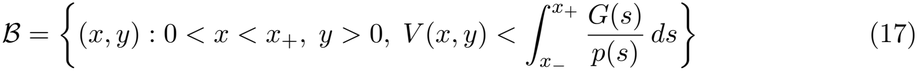

*is positively invariant and is contained in the basin of E*_*−*_.

Indeed, on (0, *x*_+_) the function *G* changes sign only at *x*_*−*_, so that 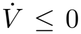. The level sets of *V* below the stated value are compact and do not touch *x* = *x*_+_. The proposition gives a sufficient and computable condition for predator establishment. The true basin is larger.

##### Box 1.

**Worked example: will an introduced predator establish?**

Take *α* = 1, *β* = 0.1, *γ* = 0.5, *δ* = 0.05, *K* = 40 and *d* = −0.8 in Model B.

**Step 1. Predator requirement**. *r* = *γ*/(*δK*) = 0.5/(0.05 × 40) = 0.25.

**Step 2. Invasion**. 1+*d* = 0.2. Since *r >* 1+*d*, the predator cannot grow from low numbers when the prey are at *K*.

**Step 3. Regime**. Here *d <* −1/2 and −1/(4*d*) = 0.3125. Since 0.2 *<* 0.25 *<* 0.3125,

Theorem 3(ii) applies and the system is bistable.

**Step 4. Equilibria**. From Eq. (14), *x*_*−*_ = 13.8 and *y*_*−*_ = 9.0 (stable coexistence), and *x*_+_ = 36.2 and *y*_+_ = 3.5 (saddle).

**Step 5. Guaranteed basin**. With 20 prey, Eq. (17) guarantees coexistence for any initial number of predators between 5.1 and 14.6.

**Step 6. Simulation**. With 20 prey, coexistence is in fact reached from about 2.4 to 25 predators, so the guaranteed basin is conservative. With the prey at carrying capacity, between about 4 and 23 predators are needed.

**Reading**. Too few predators fail because the prey reach high density, where consumption per predator is low. Too many also fail: they nearly exhaust the prey, decline, and are too few when the prey recover. Under additivity (*d* = 0), with the same *r*, any introduction succeeds.

Figure 3a shows the example of Box 1. The basin of coexistence is bounded on both sides: with few predators, or with too many, the prey approach *K* and the predator is lost.

**Figure 3:**
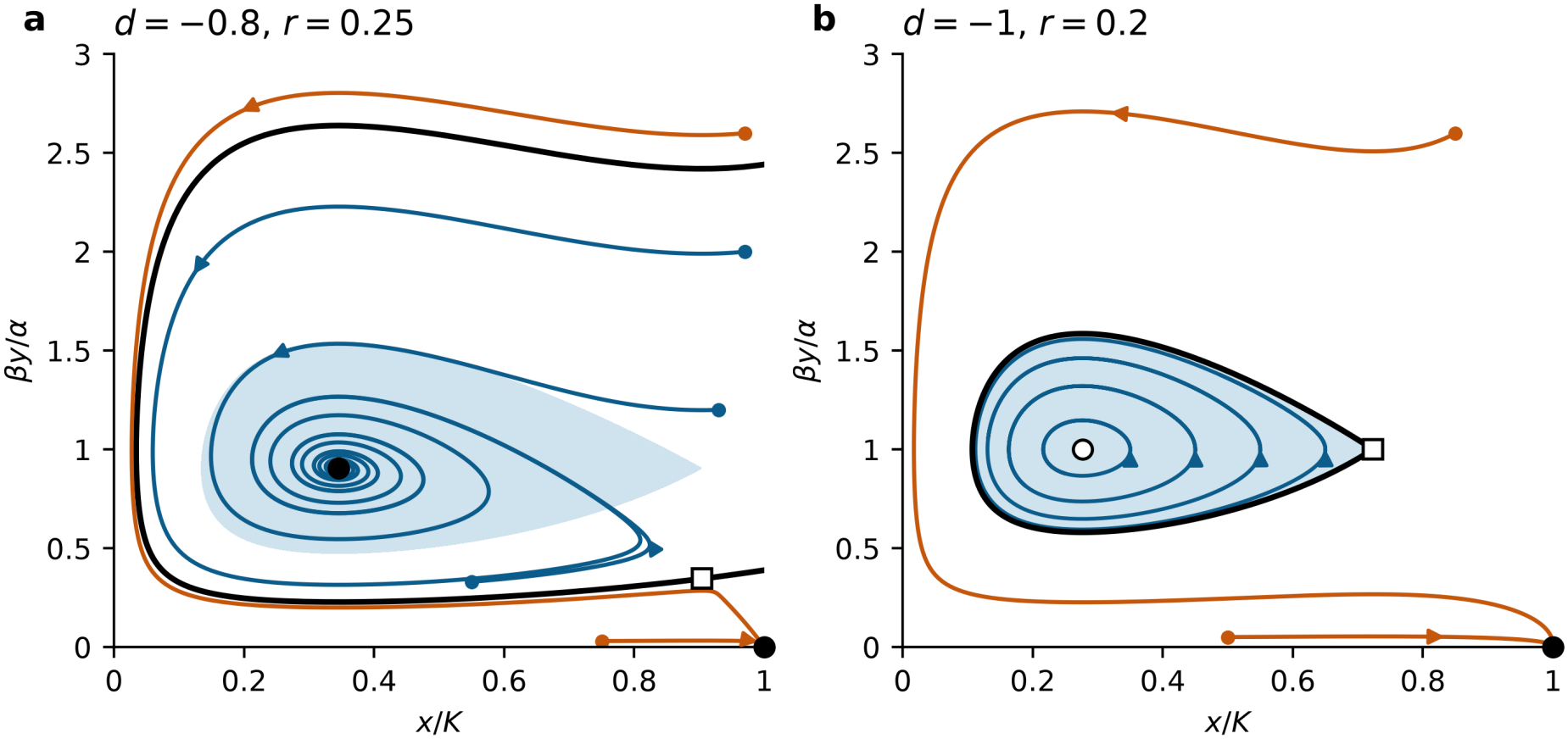
Model B with *δK*/*α* = 2. Blue area: basin guaranteed by Proposition 1. Circle in the blue area: *E*_*−*_. Square: saddle *E*_+_. Circle at (1, 0): prey without predators. (a) Bistability, with the parameters of Box 1. The black curve is the stable manifold of the saddle, which separates the solutions that reach coexistence (blue) from those that lose the predator (orange). (b) With *d* = −1, periodic orbits are bounded by the homoclinic orbit (black). Outside it the predator is lost.

### 4.3 The case *d* = −1

#### Proposition 2.

*In Model B with d* = −1 *and* 0 *< r <* 1/4, *the coexistence equilibria are* 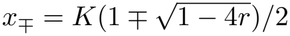, *both with y* = *α*/*β. The function V is a first integral. Non-stationary orbits in ℬ are periodic around the centre E*_*−*_. *The set ℬ is bounded by an orbit homoclinic to the saddle E*_+_. *The other solutions in* Ω^*◦*^ *tend to* (*K*, 0), *except those on the stable manifold of E*_+_. *If r >* 1/4 *there is no coexistence equilibrium and every solution in* Ω^*◦*^ *tends to* (*K*, 0).

The proof is in Appendix A. Model B does not satisfy the hypothesis *G*(*K*) *>* 0 of Theorem 1(ii), since *G*(*K*) = −*γ* when *d* = −1. For this reason periodicity is restricted to ℬ.

For *d <* −1, Eq. (15) shows that *E*_*−*_ is unstable where it exists with positive consumption, and Corollary 1 excludes periodic orbits in that region. Theorem 1(iii) does not apply, because *G*(*x*_*c*_) = −*γ <* 0. We make no global claim for Model B in this range.

## 5 Model A

In Eq. (8), *G*(*x*) = *δx* −*γ* is increasing, and coexistence exists if and only if *r <* 1 (for *d* ≥−1). The equilibrium is

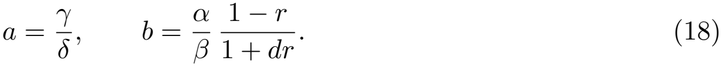

Theorem 1 applies directly: global stability for every *d >* −1, periodic orbits for *d* = −1 and repulsion for −1/*r < d <* −1. The equilibrium level of the prey does not depend on *d*. That of the predator decreases with *d*.

At *d* = −1 the first integral is explicit,

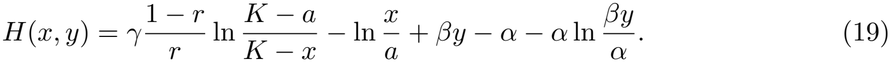

The period of small orbits is 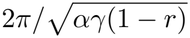, longer than that of the classical model by a factor (1 −*r*)^*−*1/2^, and the time averages on any orbit are ⟨*x*⟩ = *a* and ⟨*y*⟩ = *α*/*β*.

Comparing Models A and B allows a direct experimental test. With *d* = 1 and *r* = 0.25, the predator needs *x* = 0.25*K* to grow in Model A and *x* ≈0.207*K* in Model B. Between these values the models predict opposite signs for 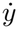.

## 6 Numerical and statistical methods

### 6.1 Simulations

The reference parameters are those of Box 1, *α* = 1, *β* = 0.1, *γ* = 0.5, *δ* = 0.05 and *K* = 40, in arbitrary units of density and in days, which give *r* = 0.25. They are illustrative. The equations were integrated with LSODA in SciPy (Virtanen et al., 2020), and with DOP853 for the periods, with relative tolerance 10^*−*8^ or smaller and absolute tolerance 10^*−*10^ or smaller. To check Theorem 1 beyond Models A and B, we drew random members of the family of Eq. (4) with *ϕ* = (*x*/*K*)^*θ*^, 0.5 ≤*θ*≤ 2.5, and three forms of *G* (linear, saturating and power). The simulations check the proofs and do not replace them.

### 6.2 Identification with synthetic data

A parameter is practically identifiable if the data pin it down even when the other parameters are unknown. In a preliminary check where the other parameters were held at their true values, *d* looked well determined. But that approach does not tell us whether *d* can actually be estimated in practice, because other parameters can compensate for its effect (Raue et al., 2009). So we repeated the assessment with all parameters free.

We generated daily time series over 40 days in independent cultures, with lognormal noise of 3% or 10%. We compared five designs (Table 3), three values of *d* in Model B (−0.5, 0, and 0.8) and two in Model A (−0.5 and 0.8). In half of the scenarios, each culture had its own parameters, with 5% lognormal variation around the reference values. Each combination had 100 replicates, for a total of 10,000 data sets.

**Table 3:** Designs compared, with the initial densities (*x*_0_, *y*_0_) of each culture. A prey-only culture has *y*_0_ = 0.

| Design | Cultures | Initial densities |
|---|---|---|
| Narrow, 2 | 2 | (13, 8), (22, 5) |
| Narrow, 4 | 4 | (13, 8), (22, 5), (18, 11), (8, 9) |
| Narrow, 3 + prey-only | 4 | (13, 8), (22, 5), (18, 11), (2, 0) |
| Wide, 4 | 4 | (4, 2), (20, 2), (36, 2), (12, 10) |
| Wide, 3 + prey-only | 4 | (4, 2), (20, 2), (36, 2), (2, 0) |

For each data set, we fitted by least squares on the logarithmic scale: Model B with *d* free in [−0.99, 50], Model B with *d* = 0, and Model A with *d* free. The estimated quantities are *α, β, γ, δ, K*, and the initial densities of each culture. Each fit with *d* free started from five points, to reduce the risk of local minima. We rejected *d* = 0 when *n* ln(*S*_0_/*S*_*d*_) *>* 3.84, where *S* is the residual sum of squares, with *d* fixed at zero (*S*_0_) or free (*S*_*d*_), and *n* is the number of observations.

### 6.3 Experimental series

We used the chemostat series of Blasius et al. (2020), with algae and the rotifer *Brachionus calyciflorus*, in the copy distributed by one of the authors (Blasius, 2019). Of the ten experiments we excluded, before the analysis, the two with a pulsed nutrient supply (C8 and C9), because the models are autonomous. This left eight series, with 74 to 358 usable samples. We added one series of *Paramecium aurelia* and *Didinium nasutum* from Veilleux (1979), with 71 samples, in the version distributed with the R package dsem. Days without a positive count of one of the species were removed.

We compared five models with the same logistic prey equation: additive (*d* = 0), A, B, the saturating type II response (Holling, 1959; Rosenzweig and MacArthur, 1963) and the Beddington–DeAngelis response (Beddington, 1975; DeAngelis et al., 1975), in which consumption is *βxy*/(1 + *c*_1_*x* + *c*_2_*y*) and predators interfere with one another. In A and B we restricted *d* to [−0.99, 1000] and set consumption to zero if 1 + *dx*/*K* became negative.

The criterion was out-of-sample prediction. From each observation the model is integrated to the next three samples, and the residuals are computed on the logarithmic scale. The parameters were fitted to one half of the series and evaluated on the other, in both directions, with twelve starting points per fit. We summarise the error by the root mean square error (RMSE) over the two species and the three horizons, and include as a reference the forecast that nothing changes. As the independent unit is the series, the comparison uses the geometric mean over the nine series of the ratio of the RMSE to that of the additive model.

## 7 Numerical results

### 7.1 Check of the theorems

The identities in Eqs. (6), (7), (11), (15) and (19) were checked by symbolic computation. In the random members of the general family, all 150 solutions with *d* between −0.9 and 3 converged to *E*. With *d* = −1, the relative variation of *V* along 150 orbits did not exceed 3× 10^*−*8^. With *d <* −1, all 150 solutions started near *E* left *R* through *x* = *x*_*c*_ in finite time. In Model B, the classification of Theorem 3 matched the fate of the simulations in all 400 pairs (*d, r*) drawn. One hundred of them were drawn inside the bistable region, which is narrow, and we avoided pairs very close to the boundaries, where convergence is slow. All 300 initial conditions drawn in ℬ, with *d* = −0.8 and *r* = 0.25, converged to *E*_*−*_.

The period of the orbits at *d* = −1 grows with amplitude (Fig. 4). In Model A the growth is gradual, and the period diverges only as the orbit approaches the carrying capacity. In Model B the divergence occurs at the saddle, at *x*_+_ = 0.72*K* for *r* = 0.2. A wide and slow oscillation in Model B thus indicates that the predator is close to being lost.

**Figure 4:**
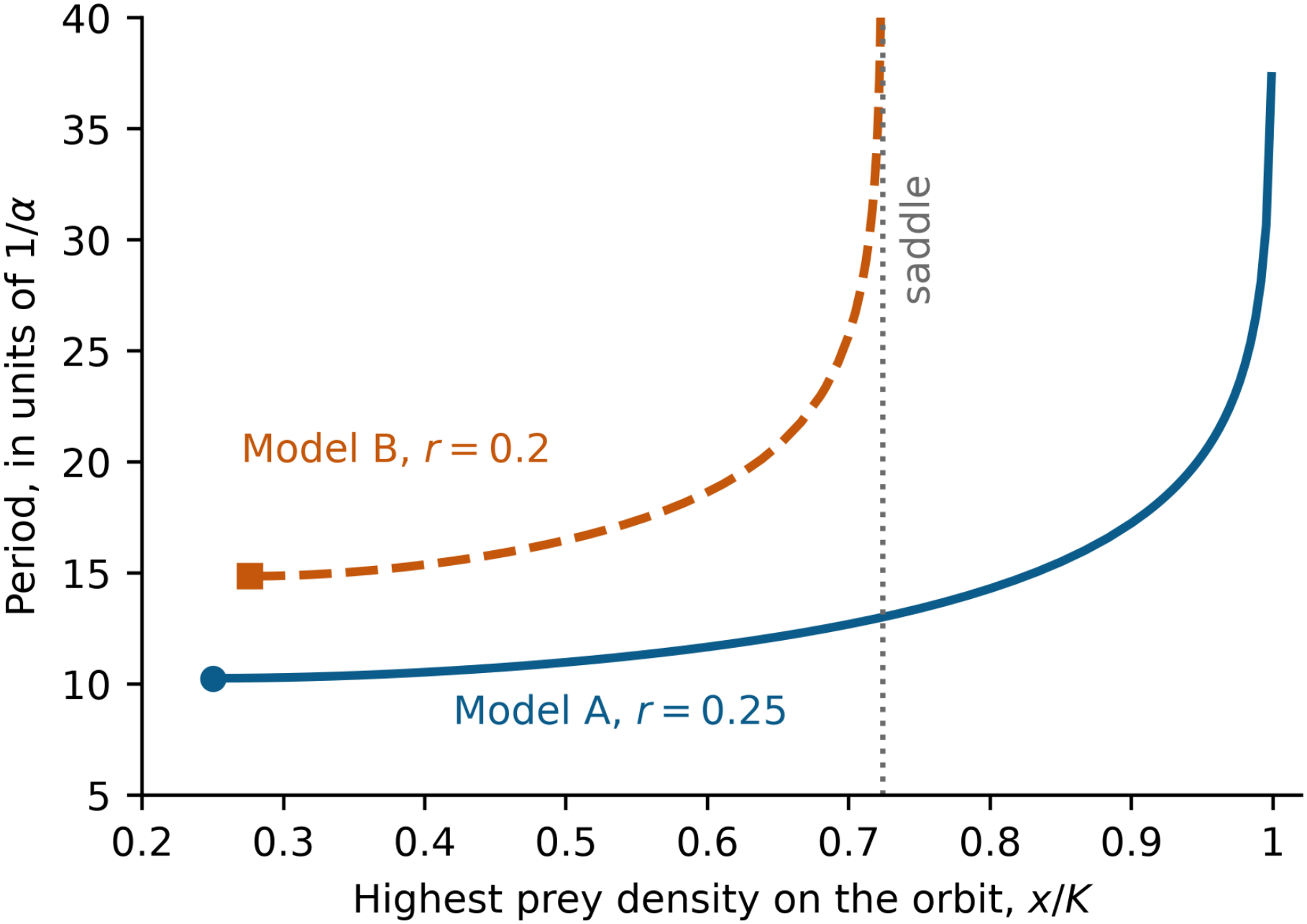
Period of the orbits at *d* = −1 as a function of the highest prey density, with *δK*/*α* = 2. Symbols: linear limit. Dotted line: saddle of Model B.

### 7.2 What is needed to estimate *d*

With four narrow cultures, 10% noise and parameters that vary by 5% among cultures, the 5th to 95th percentile range of the estimates ran from −0.13 to 39 when the true value was 0.8 (Fig. 5c, Table 4). In such designs *α, K* and *d* compensate for one another: a culture that oscillates near equilibrium says little about prey growth at extreme densities.

**Table 4:** What each design achieves with 10% noise and parameters that vary by 5% among cultures. Second column: 5th to 95th percentile range of the estimate when Model B generated the data with *d* = 0.8 (the upper limit allowed in the fit was 50). Last two columns: fraction of replicates in which the correct Model B was clearly preferred to Model A, that is, with a difference in *n* ln *S* above 6.

| Design | Range of the estimate (*d* = 0.8) | B preferred, *d* = −0.5 | B preferred, *d* = 0.8 |
|---|---|---|---|
| Narrow, 2 | −0.23 to 50 | 0.10 | 0.05 |
| Narrow, 4 | −0.13 to 39 | 0.12 | 0.12 |
| Narrow, 3 + prey-only | 0.63 to 0.95 | 0.09 | 0.98 |
| Wide, 4 | 0.35 to 1.93 | 0.69 | 0.52 |
| Wide, 3 + prey-only | 0.66 to 1.00 | 0.96 | 0.97 |

**Figure 5:**
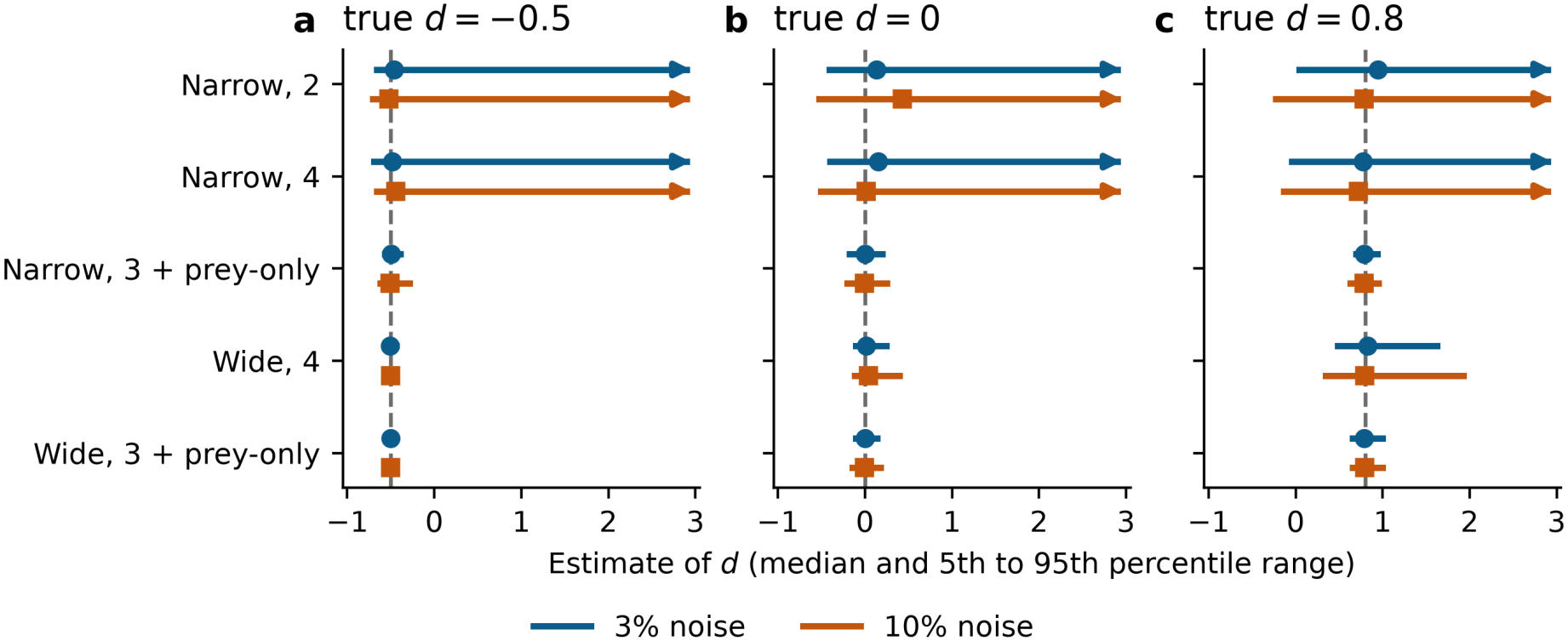
Estimates of *d* in synthetic data from Model B, with all parameters free and parameters that vary by 5% among cultures. Symbols: medians of 100 replicates. Bars: 5th to 95th percentile range. Arrows: ranges that extend beyond the plot. Dashed lines: true value. The designs are given in Table 3.

The change that helped most was to replace one of the four cultures by a prey-only culture. With the others unchanged, the range became 0.63 to 0.95. Widening the initial densities without the prey-only culture had a smaller effect, with a range of 0.35 to 1.93. The two measures together gave 0.66 to 1.00.

Three results limit how far we can use the test of *d* = 0 (Table 5). First, narrow designs that do not include a prey-only culture have little power. Second, when parameters vary from culture to culture, the rejection rate when *d* is truly 0 climbs from the nominal 0.05 to as high as 0.27 with 3% noise. The day-to-day error underestimates the uncertainty, so the culture has to be treated as the unit of replication. Third, the estimate depends on the model. Fitting Model B to data generated by Model A with *d* = 0.8 gave medians between 0.11 and 0.68, depending on the design and the noise level. So a precise estimate of *d* can still be wrong if predator production is misspecified.

**Table 5:** Fraction of replicates in which *d* = 0 was rejected, with data generated by Model B and 10% noise. In the columns with true *d* = 0, the nominal value is 0.05. Same: all cultures share the same parameters. Varied: parameters vary by 5% among cultures.

| Design | *d* = −0.5, same | *d* = 0, same | *d* = 0.8, same | *d* = −0.5, varied | *d* = 0, varied | *d* = 0.8, varied |
|---|---|---|---|---|---|---|
| Narrow, 2 | 0.25 | 0.07 | 0.22 | 0.36 | 0.11 | 0.14 |
| Narrow, 4 | 0.47 | 0.07 | 0.36 | 0.40 | 0.11 | 0.29 |
| Narrow, 3 + prey-only | 1.00 | 0.08 | 1.00 | 0.96 | 0.08 | 1.00 |
| Wide, 4 | 1.00 | 0.09 | 0.98 | 1.00 | 0.09 | 0.96 |
| Wide, 3 + prey-only | 1.00 | 0.07 | 1.00 | 1.00 | 0.16 | 1.00 |

Telling Model A from Model B can also depend on wide densities. With *d* = −0.5, the correct model was clearly preferred in 96% of replicates in the wide design with a prey-only culture and in 9% in the narrow design with one (Table 4). With *d* = 0.8 both designs separated the models in 97% or more of the replicates.

### 7.3 Experimental series

The additive model beat the no-change forecast in seven of the nine series (Table 6, Fig. 6). The deformation term added little. The mean error of Model A was 1.0% lower than that of the additive model, and that of Model B was practically the same. Neither difference can be distinguished from chance with nine series. The Holling type II response did not improve prediction either. The Beddington–DeAngelis model reduced the error in all nine series, by 7.1% on average, and by about 16% in the two with the highest nutrient concentration (C6 and C7). The fitted values of *d* cannot be interpreted. In Model B the sign of *d* changed from one half of the series to the other in four of the nine series. In three, one of the fits reached the upper limit of 1000. In that situation the *x*^2^*y* term dominates and *d* can no longer be separated from *β* and *K*. The result agrees with the synthetic study: series from a single cycling culture, without a prey-only culture, do not determine *d*.

**Table 6:** Out-of-sample prediction error in nine series, relative to the additive model. A ratio below 1 means a smaller error. Series improved: number of series, out of nine, with a smaller error than the additive model.

| Model | Mean ratio | Range of ratios | Series improved | *p* |
|---|---|---|---|---|
| A | 0.990 | 0.943 to 1.004 | 7 | 0.055 |
| B | 1.001 | 0.979 to 1.084 | 6 | 0.43 |
| Holling II | 1.006 | 0.988 to 1.075 | 2 | 0.43 |
| Beddington–DeAngelis | 0.929 | 0.835 to 0.989 | 9 | 0.004 |
| No change | 1.185 | 0.882 to 1.493 | 2 | 0.039 |

*p*: two-sided Wilcoxon test on the logarithm of the ratio over the nine series, without correction for multiple comparisons. The additive model has five parameters, A, B and Holling II have six, and Beddington–DeAngelis has seven.

**Figure 6:**
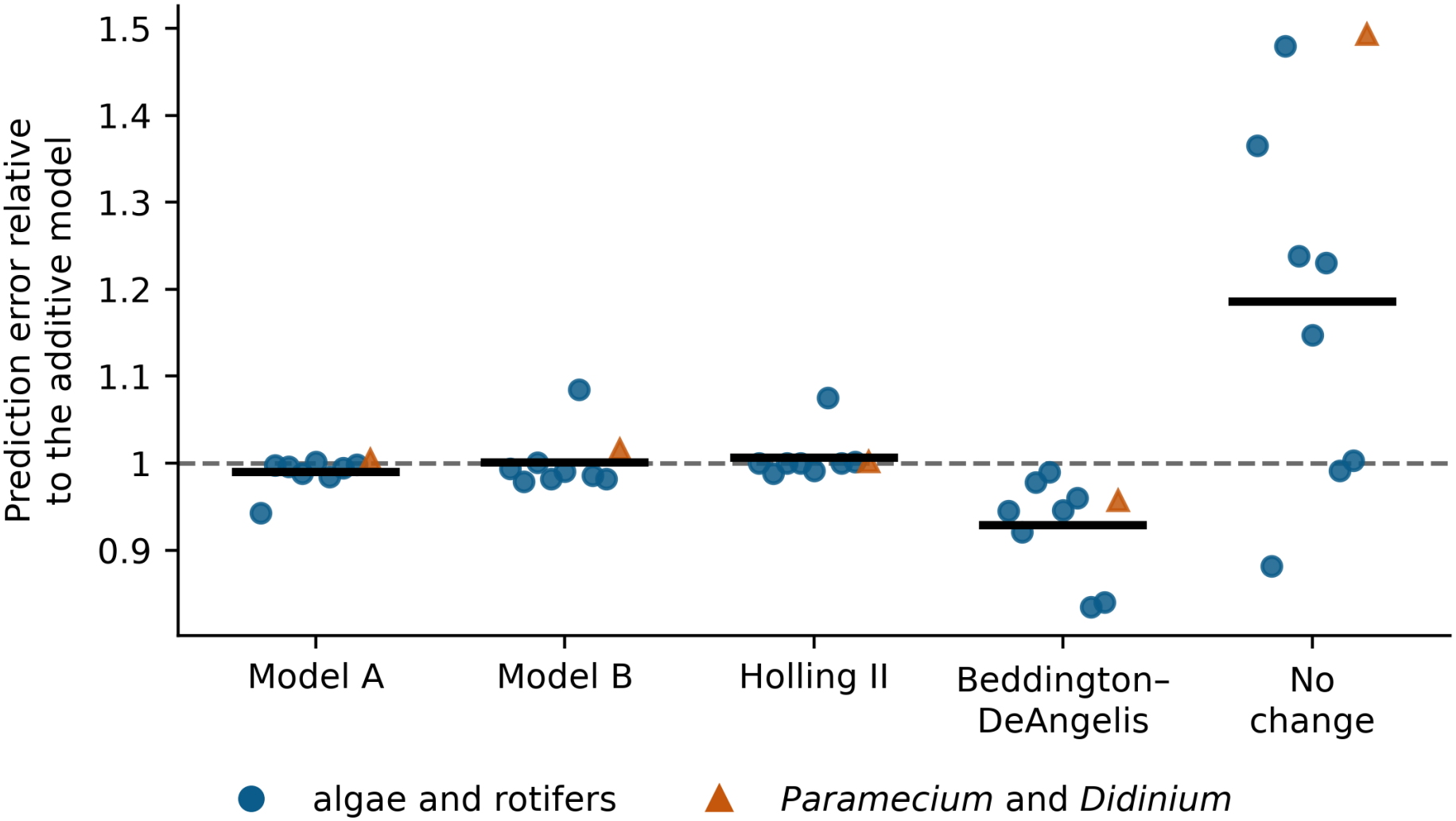
Out-of-sample prediction error relative to the additive model. Each symbol is one series. Black bars: geometric means. Values below 1 indicate better prediction than the additive model.

## 8 Beyond predator–prey systems

The deformed sum was not built with ecology in mind. This section asks where else the same rule holds, under what conditions its parameter can be compared, and what it delivers in one applied case: how crops respond to fertilisers. None of this is used in the theorems. The section is about the rule in Eq. (1) as a way of combining two effects, not about the dynamics covered in Sections 3 to 5.

### 8.1 Which quantities combine in this way

Many quantities are not additive: the value for the whole is not the sum of the values for the parts. In statistical physics they are often called non-extensive. We speak of additivity, because extensivity refers strictly to how a quantity grows with the size of a system. A natural question is why the correction should be the product *d uv* and not some other term. The next result gives a reason.

#### Proposition 3.

*Let F* (*u, v*) *be a polynomial with real coefficients such that a null effect changes nothing, F* (*u*, 0) = *u and F* (0, *v*) = *v, and the grouping of three effects is irrelevant, F* (*F* (*u, v*), *w*) = *F* (*u, F* (*v, w*)). *Then F* (*u, v*) = *u* + *v* + *d uv for some real d*.

*Proof*. Let *m* be the degree of *F* in *u*, with leading coefficient *a*_*m*_(*v*) ≢0. As a polynomial in *u, F* (*F* (*u, v*), *w*) has degree *m*^2^, with leading coefficient *a*_*m*_(*w*) *a*_*m*_(*v*)^*m*^, and *F* (*u, F* (*v, w*)) has degree *m*. Hence *m*^2^ = *m* and, since *F* (*u*, 0) = *u, m* = 1. The same argument applies to *v*. Thus *F* = *c*_0_ + *c*_1_*u* + *c*_2_*v* + *d uv*, and the first condition gives *c*_0_ = 0 and *c*_1_ = *c*_2_ = 1.

The deformed sum is therefore the only polynomial rule with these two properties, and the usual sum is its case *d* = 0. In the theory of formal groups it is known as the multiplicative group law, and laws of this kind have been used to classify entropies (Tempesta, 2016). We include the proof because it is short and shows which assumptions matter. By Eq. (2), for *d* ≠ 0 the rule holds exactly when the quantities 1 + *du* multiply. Table 7 gives examples.

**Table 7:** The same rule in different fields. In the first three rows the value of *d* follows from the definition of the quantity. In the last two it is a hypothesis, and *d* has to be estimated.

| Quantity *u* | What multiplies, 1 + *du* | *d* | Status |
|---|---|---|---|
| Tsallis entropy *S<sub>q</sub>* of independent systems (with *k* = 1) | ∑<sub>*i*</sub> *p*<sub>*i*</sub><sup>*q*</sup> | 1 − *q* | exact |
| Probability that an independent agent acts (Bliss independence) | probability that it does not act | −1 | exact |
| Successive relative changes, such as growth or linear strain | ratio of final to initial value | +1 | exact |
| Pressures on a prey population (this article) | 1 + *dφ*(*x*) and 1 + *dβy*/*α* | any | hypothesis |
| Relative yield gains from two nutri-ents (Section 8.3) | 1 + *du<sub>i</sub>* and 1 + *dv<sub>j</sub>* | any | hypothesis |

The first row is the pseudo-additivity of Tsallis (1988), from which the algebra of the *q*-sum was developed (Nivanen et al., 2003; Borges, 2004). Being non-additive is not enough to belong to the table. The sum of relativistic velocities, (*u* + *v*)/(1 + *uv*), and the combination of independent standard deviations, 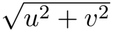, are associative and have zero as neutral element, but they are not polynomials and no constant *d* describes them. In data, the characteristic mark of the deformed sum is a deviation from additivity proportional to the product of the two separate effects at every level. This is the pattern sought by the classical test of Tukey (1949), with one degree of freedom for non-additivity.

### 8.2 When the value of *d* can be compared

If the unit of measurement changes by a factor *λ >* 0, the rule keeps its form but not its parameter:

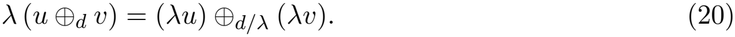

Any *d* ≠ 0 can thus be turned into +1 or −1 by choosing *λ* = |*d*|. When the unit is arbitrary, only the sign of *d* has meaning. Its value has meaning when the problem itself fixes the unit. This is the case in the predator–prey family, where a pressure of 1 is the one that stops growth, and it is why the threshold *d* = −1 is a property of the system and not a convention. For the same reason, the *d* of a predator–prey system, of a fertiliser trial and of an entropy should not be compared as numbers. What the fields share is the form of the rule and the meaning of its sign.

### 8.3 An agricultural application: fertiliser trials

#### Question and model

A crop receives two nutrients. Does the joint gain equal the sum of the separate gains? Let *Y*_0_ be the yield without fertiliser, and *u*_*i*_ and *v*_*j*_ the relative gains produced by level *i* of one nutrient and level *j* of the other when each is applied alone. We write the expected yield as

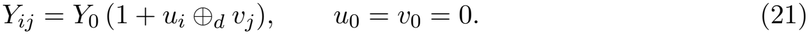

Here *d* = 0 means that the gains add and *d* = 1 that the yield ratios multiply. The gains are free parameters, one per level, so that no response curve is assumed. With *d <* 0 the model has a direct agronomic reading. Setting *Y*_max_ = *Y*_0_(1 − 1/*d*), Eq. (21) is identical to

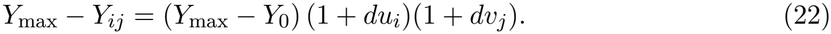

Each nutrient closes a fraction −*du*_*i*_ or −*dv*_*j*_ of the yield gap *Y*_max_ −*Y*_0_, and the fractions left open multiply. Measured as a fraction of the gap, the gains combine with *d* = −1, that is, by Bliss independence. A single parameter thus covers the additive model, the multiplicative model and a common yield ceiling.

#### Data and fits

We analysed five factorial trials with many levels of each nutrient, all taken from the R package agridat (Wright, 2026). Four come from Heady et al. (1955): lucerne (alfalfa) and red clover with phosphorus and potassium, and maize with nitrogen and phosphorus, in 1952 and again in 1953 on the same plots, to measure the residual effect. Each has 57 of the 81 combinations of nine levels, with two replicates. The fifth is a clover pasture with phosphorus and sulphur, five levels of each and one mean per combination (Dodds et al., 1995). We fitted Eq. (21) by least squares and got the interval for *d* from the likelihood profile. We compared it, using the Akaike information criterion (AIC), with the additive and multiplicative models, with an additive model cut off at a yield ceiling (plateau), with the law of the minimum, in which only the scarcer nutrient limits yield, and with the square-root surface that Heady et al. (1955) preferred for lucerne. We also left out each treatment combination in turn, both to see how much the evidence depends on it and to predict it from the others. For this prediction we used a version with smooth gains, 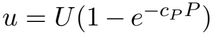 and 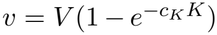, which has six parameters, like the square-root surface.

#### Results

The trials fall into two groups (Table 8, Fig. 7). In the clover pasture and in both maize trials the joint gain clearly exceeded the sum of the separate gains. The additive model was worse by 15 to 81 AIC units, this result did not depend on the unfertilised plots, and the deformed sum reduced the error in predicting omitted combinations by 23% to 31%. In maize, neither nutrient had much effect without the other. The separate gains are then close to zero, the product term carries almost all the response, and *d* has a lower limit but no upper one. This is the pattern of co-limitation, common in plant communities (Harpole et al., 2011), and the law of the minimum describes it as well or better in the 1952 trial (by 8 AIC units, against a loss of 3 in 1953). In the clover pasture *d* was compatible with the multiplicative value of 1.

**Table 8:** The deformed sum in five fertiliser trials. AIC support: AIC of the additive model minus that of the deformed sum, with free gains; positive values favour the deformed sum. Error ratio: prediction error for omitted combinations, deformed sum over additive model, with smooth gains; values below 1 favour the deformed sum.

| Trial | Plots | *d* (95% interval) | AIC support, all | AIC support, no ctrl | Error ratio |
|---|---|---|---|---|---|
| Lucerne, P and K | 114 | −0.57 (−0.74 to −0.42) | 22.2 | 1.2 | 1.04 |
| Red clover, P and K | 114 | −0.62 (−1.52 to 6.2) | −1.7 | −2.0 | 1.01 |
| Clover pasture, P and S | 25 | 3.8 (0.72 to 460) | 14.8 | 14.6 | 0.77 |
| Maize 1952, N and P | 114 | above 1.4, no upper limit | 81.1 | 34.0 | 0.69 |
| Maize 1953, residual N and P | 114 | above 7.6, no upper limit | 65.5 | 62.0 | 0.75 |

The clover pasture has one mean per combination. The parametric bootstrap interval for lucerne is −0.77 to −0.40. As the trials were chosen after an exploratory survey, the AIC differences are descriptive: they suggest hypotheses and do not confirm them.

**Table 9:** Glossary of technical terms used in this article.

| Term | Meaning in this article |
|---|---|
| Additive quantity | one whose value for the whole is the sum of the values for the parts |
| Basin of attraction | the set of initial densities from which the system reaches a given equilibrium |
| Bistability | two stable outcomes for the same parameters; the initial densities decide between them |
| Bliss independence | the rule in which two agents act independently, so that the fractions that escape each of them multiply |
| First integral | a quantity that stays constant along every solution |
| Functional response | consumption per predator as a function of prey density |
| Globally asymptotically stable | reached from any positive initial densities in the domain, and not only from nearby ones |
| Homoclinic orbit | a solution that leaves a saddle and returns to the same saddle |
| Identifiable parameter | one that the data determine when the other parameters are also unknown |
| Lyapunov function | a function that never increases along solutions and so shows where they settle |
| Nullcline | the curve on which the growth rate of one species is zero |
| Numerical response | per-capita growth rate of the predator as a function of prey density |
| Out-of-sample prediction | prediction of data that were not used to fit the model |
| Saddle | an equilibrium that attracts along one direction and repels along another |
| Yield gap | difference between the highest attainable yield and the yield without fertiliser |

**Figure 7:**
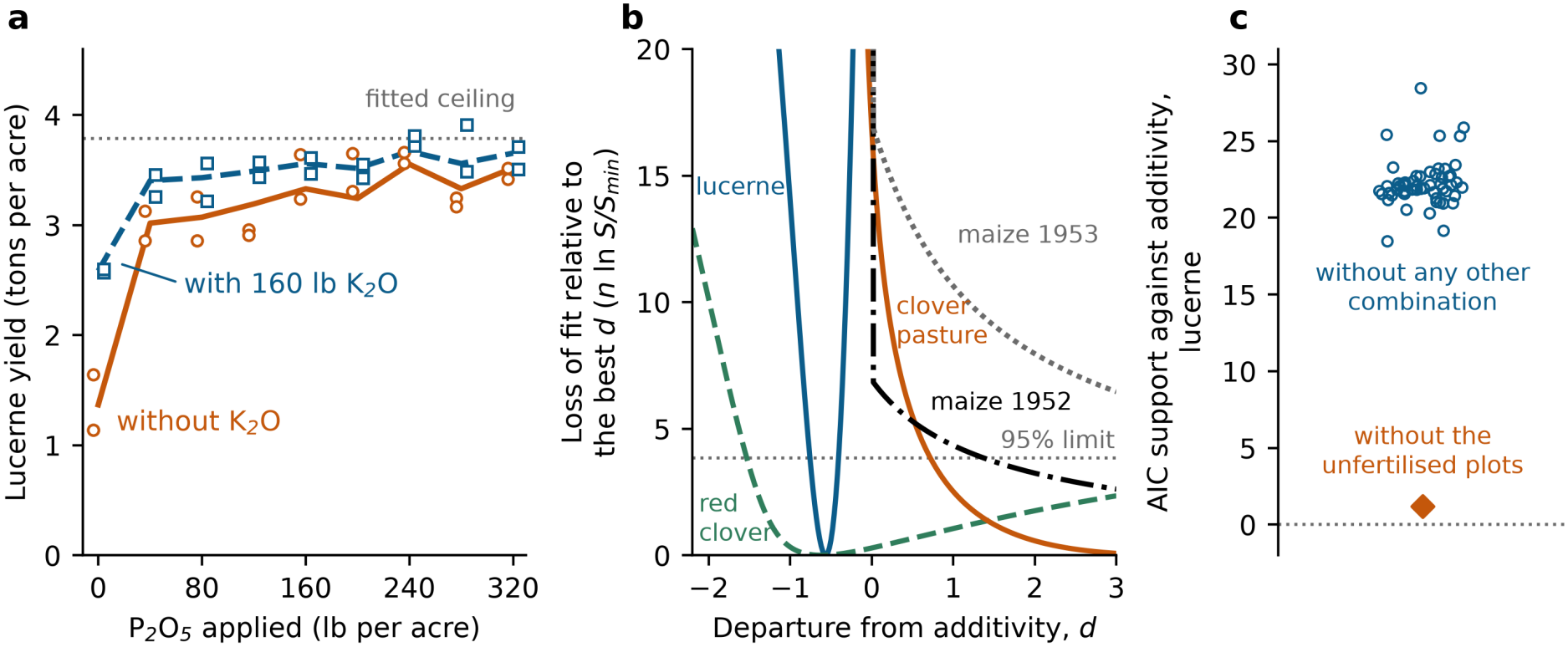
The deformed sum in fertiliser trials. (a) Lucerne yield against phosphorus, without potassium (circles, solid line) and with 160 lb of K_2_O per acre (squares, dashed line). Symbols: plots. Lines: fit of Eq. (21) with *d* = −0.57. (b) Likelihood profiles of *d* in the five trials. Values below the dotted line lie within the 95% interval. (c) AIC support against additivity in lucerne when each treatment combination is removed in turn. Diamond: removal of the unfertilised plots.

In lucerne the estimate was negative, *d* = −0.57, which corresponds to a fitted ceiling of 3.8 tons per acre against 1.4 without fertiliser. The deformed sum fitted better than the additive model (by 22 AIC units), the multiplicative model (28), the plateau (7) and the square-root surface (11). The evidence is nevertheless fragile. It rests on the two plots that received no fertiliser: without them the advantage over additivity falls to 1 AIC unit, whereas removing any other combination leaves it at 18 or more (Fig. 7c). Nor did the deformed sum predict omitted combinations better than addition. We therefore regard compensation in lucerne as a plausible reading and not as an established result. In red clover the data did not distinguish the models.

#### What the application shows

The rule carries over to agriculture unchanged, and a single parameter tells reinforcement apart from compensation between nutrients. It also shows where the rule runs into limits. The interaction can only be measured where the separate effects are visible: in plots with no fertiliser and in plots with just one nutrient. Trials designed to estimate *d* should replicate those plots more than the others. The application is static. It has no population dynamics, and it neither supports nor contradicts the stability theorems.

#### Other agricultural data

We chose fertiliser trials after a preliminary survey of published agricultural data, which we summarise here so that the choice is not mistaken for a selection of favourable cases (Appendix C, programs S6 and S7). In two of three herbicide mixtures (Sørensen et al., 2007) the fitted *d*, on the scale of doses divided by the dose of half effect, was close to −1 (−0.94 and −0.98), but the usual Hewlett isobole fitted equally well. In the third the data did not depart detectably from dose additivity. In a grassland experiment with four species (Kirwan et al., 2014) *d* was positive (1.10), but the usual interaction terms fitted better, by about 7 AIC units. For barley grown with mustard, the departure from additivity was small (*d* = −0.10). In cereal–legume intercrops (Mahmoud et al., 2024) almost no single trial determined *d*. These analyses were exploratory, and their intervals are only approximate.

## 9 Discussion

### 9.1 Scope of the threshold

Our central result is that, within the model family defined by Eq. (4) and under hypotheses (H1) and (H2), stability is governed solely by the sign of 1 + *d*, irrespective of the functional form of intraspecific competition or the specifics of the predator’s numerical response. The proof strategy itself is classical. Hsu (1978) employed a Lyapunov function of the same form alongside a geometric criterion equivalent to requiring that the prey nullcline lie above *b* to the left of *a* and below it to the right. Subsequent extensions and complementary criteria were established by Harrison (1979), Cheng et al. (1982), Kuang (1990), and Liu (2005). The novelty of our work lies in demonstrating that, once competing pressures combine via Eq. (1), this geometric condition collapses to a single-parameter threshold carrying a clear ecological interpretation—and in characterising the dynamics both at and below this critical value. While we did not encounter this exact formulation in the literature we surveyed, we note that our search was not systematic.

The critical value has a straightforward interpretation. Bliss independence is often treated as a neutral null hypothesis for combined effects (Schäfer and Piggott, 2018; Dey and Koops, 2021). Within the dynamical system, however, it is not neutral: it represents the limiting case in which competition ceases to damp the oscillations. The additive hypothesis, by contrast, is stabilising. The choice of a null model for combining pressures—usually debated in terms of instantaneous effects—therefore carries consequences for the stability a model predicts.

The case *d* = −1 is structurally unstable: an arbitrarily small perturbation of the model destroys the periodic orbits. We do not propose it as a description of natural cycles, but rather as a boundary between regimes. Near it, damping is slow, at a rate proportional to 1 + *d*, so the relaxation time grows as 1/(1 + *d*). Under environmental or demographic noise, oscillations may therefore persist for a long time as transients, without a limit cycle. We did not simulate this case.

### 9.2 Models A and B are not interchangeable

The global stability threshold at *d* = −1 holds for Model A. When the deformation changes ingestion, coexistence ceases to be the only outcome already at *d* = *r* − 1, if *r <* 1/2. The difference matters for applications. In biological control, for example, Model A with *d >* −1 predicts that the predator establishes whenever *r <* 1. Model B predicts that, between the two limits of Theorem 3(ii), a small introduction fails and a larger one may succeed (Box 1). Telling the two apart requires measuring ingestion or predator production, and not only prey densities.

### 9.3 Relation to saturating responses

Consumption per predator in Model B, *βx*(1 + *dx*/*K*), is a parabola. For *d <* 0 and small *x* it agrees to second order with the Holling type II response, *βx*/(1 + *βt*_*h*_*x*), where *t*_*h*_ is the handling time and

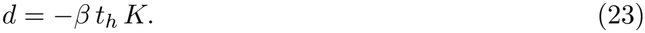

The agreement does not extend to high densities, where the Holling response keeps increasing. With that response, the prey nullcline in units of *u* is proportional to (1 −*u*)(1 −*du*), a parabola whose maximum, for negative *d*, lies at a positive density *u*_*c*_ = (1 + *d*)/(2*d*) only if *d <* −1. The criterion of Rosenzweig and MacArthur (1963) then gives instability and a limit cycle if *d <* −1 and the equilibrium fraction lies below *u*_*c*_. The same value *d* = −1 thus appears as a necessary condition for cycles, now with consumption that is always positive. A saturating variant is therefore the appropriate extension for studying the region *d <* −1 with a biological meaning. It does not belong to the family of Eq. (4), because its consumption is not bilinear in the two pressures.

### 9.4 Spatial heterogeneity

An effective value of *d* can arise without any change in individual behaviour. If prey and predators are unevenly distributed in space and local consumption is *βxy*, mean consumption is

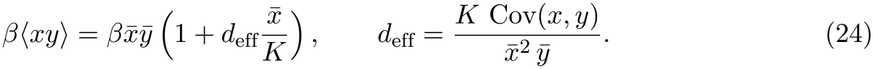

Co-aggregation gives *d*_eff_ *>* 0 and segregation gives *d*_eff_ *<* 0. As the covariance changes consumption, the correction also enters predator production, which corresponds to Model B. Two caveats are needed. The spatial variance of the prey also changes mean competition, since 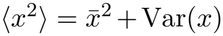. And Eq. (24) defines *d*_eff_ at one instant: it is constant only if the covariance follows 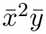 over time. Experiments with mites in patchy environments (Huffaker, 1958) show that spatial structure changes persistence, but they do not measure this quantity.

### 9.5 Implications for experiments

The results suggest a minimum protocol for measuring *d*.

(i) Grow a prey-only culture from low density to carrying capacity, to fix *α* and *K*.

(ii) Start mixed cultures at very different prey densities.

(iii) Measure consumption or predator production directly, to tell Model A from Model B.

(iv) Use several cultures per condition, and treat the culture as the unit of analysis.

(v) Compare the deformed model with saturating and predator-dependent responses, and not only with *d* = 0.

Item (v) follows from the real series, in which dependence on predator density explained more than the *d xy* term did. The protocol should be feasible with algae and rotifers or with protozoa. Long series from a single cycling culture, however extensive, do not replace extreme densities and prey grown alone.

### 9.6 Why the earlier competition data gave a different answer

Our earlier preprint (Mundim and Mundim, 2026) reported evidence for the deformed term in Gause’s competition experiments with *Paramecium aurelia* and *P. caudatum*. It improved the fit in two of the four experiments (*d* = −0.72 with low food and *d* = 2.46 with high food). Here it did not improve the prediction of predator–prey series. The two results do not contradict each other, because they differ in three respects. The systems differ: there, *d* combined the effects of two competitors for a shared resource; here, it combines competition among prey with predation. The criteria differ: there, models were compared by the Akaike information criterion on the same data used for fitting; here, by prediction of data not used for fitting. The information in the data also differs: the present series each come from a single predator–prey culture without a prey-only control, which our synthetic study shows to be insufficient to determine *d*. We have not applied the out-of-sample criterion to Gause’s data, so we cannot say how much of the difference is due to the system and how much to the criterion. Together, the two studies support a restrained conclusion: evidence for *d* ≠ 0 in one interaction does not carry over to another, and has to be obtained case by case.

### 9.7 Scope of the rule beyond ecology

Section 8 demonstrates that the deformed sum is not unique to population modelling. Rather, it represents the simplest associative deformation of standard addition, holding exactly for the entropies of independent systems, the probabilities of independent events, and successive relative changes. This generality serves two purposes: it establishes a unified framework in which additive, multiplicative, and independent effects lie along a single continuum, and it yields a key practical takeaway. Across both predator–prey time series and fertiliser trials alike, identifiability of *d* is driven by information at the boundaries of the experimental design—namely, prey-only cultures in predator–prey systems, and unfertilised control plots alongside single-nutrient treatments in agricultural trials.

That said, the scope of this rule should not be overstated. A departure from additivity does not automatically imply that the cross-product *uv* captures the underlying interaction. In maize, Liebig’s law of the minimum provided a better fit to one of the two trials, whereas in grassland experiments, conventional interaction terms performed better. Furthermore, values of *d* are directly comparable only across quantities normalised under the same convention (Section 8.2). Finally, a static combination rule carries no inherent implications for system stability: the threshold at *d* = −1 pertains strictly to the dynamical system analysed in Section 3.

### 9.8 Limitations

The models have two species, constant parameters and no age structure, delay or process noise. The carrying capacity is imposed. In chemostats the prey depend on a nutrient renewed by the flow, and the logistic equation is only an approximation. Rapid prey evolution changes the phase and the period of cycles in algae–rotifer systems (Yoshida et al., 2003) and is not represented. These simplifications affect all the models compared, but perhaps not equally. The interference term of the Beddington–DeAngelis response may absorb part of the effect of nutrient limitation or shading, so its better prediction does not by itself prove interference among predators.

The synthetic studies use one set of reference parameters and noise that is independent between days. The fractions in Tables 4 and 5 hold for that scenario, with *r* = 0.25. The comparison of designs should be repeated before an experiment with other values of *r* or *K*, above all near the bistable region, which the simulated values of *d* did not reach. Process noise, such as random variation in growth or dilution, was not simulated. It accumulates over time and correlates the residuals, and it may widen the ranges in Table 4 and raise the rejection rates in Table 5. State-space models, fitted with Kalman or particle filters, separate process noise from observation error and would suit future tests. In the test on real data, each prediction starts from an observation subject to error, and the next three samples are correlated. For this reason we compare out-of-sample predictions among series and do not compute confidence intervals for *d* within each series. The starting error affects all the models compared and may hide small differences between them. One-step-ahead likelihoods and moving-block cross-validation would be useful complements. Eight of the nine series come from the same study.

The deformed sum fixes the same constant *d* for all densities. Higher-order interactions may take other forms (Grilli et al., 2017), and the product of the pressures is only the simplest. The agricultural application is a reanalysis of published trials with a static model. Four of the five trials come from one study, conducted in Iowa in 1952 and 1953, and the two maize trials share the same plots. The five trials were chosen after an exploratory survey, so their tests are descriptive and not confirmatory. In competition models, a term proportional to the product of the two densities was already tested with *Drosophila* by Ayala et al. (1973).

## 10 Conclusions

When competition and predation combine through *u*⊕ _*d*_ *v*, the stability of coexistence is decided by the sign of 1 + *d*. Above *d* = −1 coexistence is globally stable, at *d* = −1 the system is integrable, and below it the equilibrium repels and the model loses biological meaning at high densities. The result holds for any increasing competition and any predator with a single growth threshold. At the threshold, which coincides with Bliss independence, the two pressures act as independent filters and competition no longer damps the oscillations.

The point at which non-additivity enters the system is important. If the deformation also changes predator production, coexistence ceases to be globally stable when the predator can no longer invade prey at carrying capacity. If the predator is undemanding (*r <* 1/2), bistability then arises, with a guaranteed basin that can be computed. Both too few and too many introduced predators can then fail to establish, which is relevant to biological control.

The parameter *d* cannot be read from just any time series. With all parameters free, it was recovered only with widely spread initial densities or, above all, with a prey-only culture. In the nine experimental series analysed, the deformed term did not improve prediction in a way distinguishable from chance, whereas interference among predators did. For now, the safest use of the deformed sum is theoretical: it places the additive and multiplicative hypotheses on one continuous axis and shows what each implies for stability.

The rule itself reaches further than ecology. It is the only polynomial way of combining two effects in which a null effect changes nothing and the order of grouping is irrelevant, and it is exact for several quantities that do not add. In fertiliser trials it separated crops in which two nutrients reinforce each other from cases in which additivity was not clearly rejected. In both settings, estimating its parameter depends on the edge of the design: prey-only cultures in one case, unfertilised and single-nutrient plots in the other. The parameter should be read on the scale fixed by each problem, and compared across fields only by its sign.

## Data and code availability

The programs, the tables with all replicates and the fitted parameters accompany the article as supplementary material (Appendix C). The chemostat data are from Blasius et al. (2020), originally deposited at https://doi.org/10.6084/m9.figshare.10045976.v1, with a copy in Blasius (2019). The *Paramecium*–*Didinium* series is from Veilleux (1979). The fertiliser data are those of Heady et al. (1955) and Dodds et al. (1995), in the copy distributed with the R package agridat (Wright, 2026) under the MIT licence, and are included in the supplementary material. The sources of the other agricultural data are given in Appendix C.

## Author contributions

K.C.M. formulated the hypotheses and the mathematical model, with the AI assistance declared below, verified the equations and their applications, identified phenomena in other fields to which the theory applies, and questioned and evaluated the output of the AI tools used in building the general model. B.P.M. checked the bibliography and reviewed the English text, both its grammar and its consistency with the aims of the first author’s project. Both authors reviewed the text against the aims of the original research project, in particular the applicability of the deformed algebra to different fields.

## Declaration of generative AI and AI-assisted technologies

The ideas in this work have several sources. The research question, the hypotheses, the choice of applications and the context of the problem are the authors’. They grew over several years of research on deformed algebra and deformed functions, through discussions between the two authors and with the support of the earlier work of other researchers, cited in the Introduction. The prey equation of Model A comes from the authors’ earlier preprint (Section 1.3). An earlier version of this study already contained the global stability of Model A for *d >* −1, its first integral at *d* = −1, partial results for Model B, and simulations and figures of both models. The authors also tested their hypotheses with Python programs of their own, developed in other projects.

During the preparation of this work the authors used the following AI tools, whose suggestions they compared with one another and with their own results.

- DeepSeek (2026) was used to convert texts into Markdown and double check the mathematical equations.
- GPT-6.2 Sol assisted in the foundational and exploratory discussions. Starting from the problem and the equations put forward by the authors, it derived the critical value *d* = −1 and the first integral of Model A, and proposed Model B, in which predator production follows consumption. The authors evaluated these results before adopting them.
- Claude (Anthropic, 2026) was used to assess earlier versions of the manuscript critically; to extend the earlier results for Model A to the general family of Eq. (4), to complete the analysis of Model B and to draft the corresponding proofs; to survey and analyse the agricultural data; to write and run the programs in the supplementary material; to check equations; to locate and check references and published data; and to draft and format much of the text and translate it into English.

For the simulations and figures of Models A and B, the authors already had results of their own and adopted the programs written with Claude for the quality and layout of the figures. The same tool was used for the programs of the identification study and of the fits to experimental and agricultural data. The work advanced in successive rounds. The authors set the questions, examined the results, identified points that needed correction, such as gaps in an earlier proof of Theorem 3, and decided what to keep.

The authors reviewed the proofs in Appendix A and agree with them. They validated the final content, whatever its origin, and take full responsibility for it. The AI tools are not authors.

## Funding

This research received no specific funding.

## Competing interests

The authors declare no competing interests. B.P. Mundim is affiliated with a company, as stated on the title page, and declares no competing interest arising from this affiliation.

## A Proofs

*Proof of Theorem 1(iii)*. In *R* we have 1 + *dϕ >* 0 and, by Eq. (7), *h* is increasing, with *h*(*x*) → *α*/*β* as *x* → 0^+^ and *h*(*x*) → ∞ as 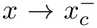. The hypothesis *d >* −1/*ϕ*(*a*) ensures that *a < x*_*c*_ and *b* = *h*(*a*) *> α*/*β*. At *x* = *x*_*c*_, 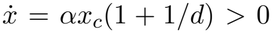, so solutions can cross this line only outwards from *R*.

*Repulsion*. Since *p* vanishes linearly at *x*_*c*_ and *G*(*x*_*c*_) *>* 0, the integral in Eq. (10) diverges to +∞ as 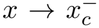, and also as *x* → 0^+^. The sublevel sets of *V* are compact in *R*. Now 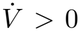 for *x* ≠ *a*, by Eq. (11). Applying LaSalle’s principle to the system with time reversed, every solution in *R* tends to *E* as *t* → −∞. Hence *E* is a repeller and there is no periodic orbit.

*Fate for t >* 0. Suppose that a non-stationary solution remains in *R*. It exists for all *t* ≥0, because 0 *< x < x*_*c*_ and, as *G* is bounded on [0, *x*_*c*_], *y* grows at most exponentially. If *V* were bounded, the solution would remain in a compact set and its limit set would be {*E*}, which contradicts *V* (*E*) = 0 with *V* increasing. Hence *V* → ∞. We divide *R* by the line *x* = *a* and by the nullcline *y* = *h*(*x*).

- **Region I** (*x > a, y < h*): *x* and *y* increase. If the solution remains there, *y* cannot have a finite limit: with *x*_*∞*_ *< x*_*c*_ there would be another equilibrium, and with *x*_*∞*_ = *x*_*c*_ we would have 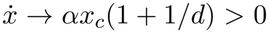 removes the term in *y*. Hence *y* → ∞ and, since *y < h*(*x*), *x* → *x*_*c*_.
- **Region II** (*x > a, y > h*): 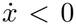 and 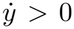. If the solution remained there, *x* would have a limit in [*a, x*_*c*_). If *y* had a finite limit, the limit point would be an equilibrium with *y > b*, which does not exist. From the entry time *t*_0_ on, *x*(*t*) ≤*x*(*t*_0_) *< x*_*c*_, so *p*(*x*) stays above a positive constant and *h*(*x*) stays bounded. If *y*→ ∞, then 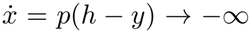 and *x* = *a* is reached in finite time.
- **Region III** (*x < a, y > h*): *x* and *y* decrease, *G*(*x*) stays below a negative constant and *y* → 0, which is incompatible with *y > h*(*x*) *> α*/*β*. The solution passes to region IV.
- **Region IV** (*x < a, y < h*): *x* increases and *y* decreases. A limit *x*_*∞*_ *< a* would give *y* → 0 and 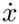 with a positive limit, and a limit *x*_*∞*_ = *a* would give 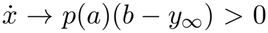. Both are contradictory. The solution crosses *x* = *a* in finite time, with *y < b*.

It remains to exclude an infinite sequence of turns. In that case the solution would cross *x* = *a*, from region IV to region I, at points (*a, y*_*n*_) with *V* (*a, y*_*n*_) → ∞, that is, *y*_*n*_ → 0. While *y* ≤ *α*/(2*β*) and *a* ≤ *x* ≤ *x*_*c*_, since 1 + *dϕ* ≤ 1 − *ϕ*,

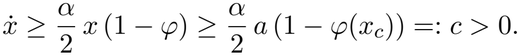

The solution reaches *x*_*c*_ in a time of at most *τ* = (*x*_*c*_ − *a*)/*c*, during which *y* ≤*y*_*n*_ exp(*τ* max *G*). For large *n* this value is smaller than *α*/(2*β*), and the solution leaves *R*, a contradiction.

### Proposition A1.

*In Model A with* −1/*r < d <* −1, *every solution that crosses x* = *x*_*c*_ *diverges in finite time*.

*Proof*. For *x > x*_*c*_ = *K*/|*d*| and *y >* 0,

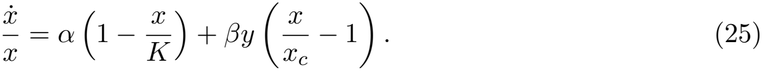

At *x* = *x*_*c*_ the rate is positive, and for *x*_*c*_ *< x* ≤ *K* as well. Hence there is *x*_1_ *> x*_*c*_ such that *x*(*t*) ≥ *x*_1_ from some instant on. As *x*_1_ *> x*_*c*_ *> a*, 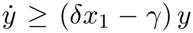 and *y* grows at least exponentially for as long as the solution exists. With *x*/*x*_*c*_ − 1 ≥ (1 − *x*_*c*_/*x*_1_) *x*/*x*_*c*_, the second term of Eq. (25) is at least *c*_0_ *y x*, with *c*_0_ = (*β*/*x*_*c*_)(1 − *x*_*c*_/*x*_1_) *>* 0. Multiplying Eq. (25) by *x* gives 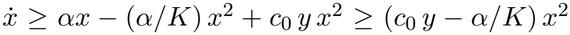. If the solution existed for all *t, y* would tend to infinity. From some instant *t*_1_ on we would have *c*_0_ *y* ≥ 1 + *α*/*K* and hence 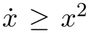.

Integration gives 1/*x*(*t*) ≤ 1/*x*(*t*_1_) − (*t* − *t*_1_), which is negative for large *t*, a contradiction.

### Lemma A1

**(boundary of the domain)**. *In Model B with d >* −1 *and r >* 1 + *d, consider a solution that starts in* Ω. *If its limit set* Λ *contains a point with x* = 0, *y* = 0 *or x* = *K, the solution tends to* (*K*, 0).

*Proof*. By Eq. (16), Λ is non-empty, compact and invariant, and it lies in {0 ≤ *x* ≤ *K, y* ≥ 0}. The point (*K*, 0) has eigenvalues −*α* and *δK*(1 + *d* − *r*) *<* 0 and is asymptotically stable. It is therefore enough to show that (*K*, 0) ∈ Λ. We consider the possible points one by one.

a. A point with *x* = *K* and *y >* 0 cannot belong to Λ. There 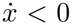, and the orbit through it, which also belongs to Λ, would come from *x > K*.
b. If (*x*_0_, 0) ∈ Λ with 0 *< x*_0_ ≤ *K*, the orbit of this point follows the axis *y* = 0 to (*K*, 0). As Λ is closed, (*K*, 0) ∈ Λ.
c. If (0, *y*_0_) ∈ Λ with *y*_0_ ≥ 0, the orbit of this point tends to (0, 0) along the axis *x* = 0, or is (0, 0) itself, so (0, 0) ∈ Λ. Choose *ε >* 0, with *ε < K*, so small that, for 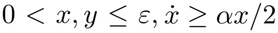 and 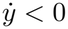. The solution passes through points (*x*_*n*_, *y*_*n*_) of this square that tend to (0, 0) at times that tend to infinity. After each of them *x* grows exponentially and *y* decreases, so the solution leaves the square through a point 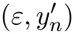 with 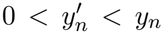. These points tend to (*ε*, 0), which therefore belongs to Λ, and case (b) applies.

### Initial states with *x > K*

Let *d >* −1 and 1 + *dx*/*K >* 0 at the initial state. While *x* ≥ *K*, 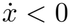. If the solution never enters Ω, *x* decreases to a limit, which can only be *K*. Integrating 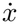 then gives 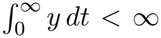. As *G* is bounded along the solution, this implies *y* → 0, and the solution tends to (*K*, 0). If *r <* 1 + *d* this is impossible, since *G*(*x*) → *G*(*K*) *>* 0 would make *y* grow.

#### Proof of Theorem 3(ii). Convergence

By Lemma A1 we may assume that Λ is a compact subset of Ω^*◦*^ = {0 *< x < K, y >* 0}. There *p*(*x*)*y >* 0, the factor 1/(*p*(*x*)*y*) is regular, and the divergence of the field multiplied by it is *h*′(*x*)/*y <* 0. The region Ω^*◦*^ has no holes. Let a closed curve in it be formed by orbits, with or without equilibria. The flux of this weighted field across the curve is zero, while the integral of the divergence over its interior is negative, which contradicts Green’s theorem. There are therefore no periodic orbits, no homoclinic loops and no cycles of several orbits joined by equilibria. By the Poincaré–Bendixson theorem, as the number of equilibria is finite, Λ is an equilibrium, a periodic orbit, or a set of equilibria and of orbits that join them. If *E*_*−*_ ∈ Λ, then Λ = {*E*_*−*_}, because *E*_*−*_ is asymptotically stable. Otherwise *E*_+_ is the only equilibrium in Λ, and the third case would be a homoclinic loop, already excluded. Hence Λ is {*E*_*−*_} or {*E*_+_}.

#### Unstable manifold of E_+_

The second row of *J* at *E*_+_ is (*y*_+_*G*′(*x*_+_), 0), with *G*′(*x*_+_) *<* 0. An eigenvector (*v*_1_, *v*_2_) of the positive eigenvalue *λ* satisfies *λv*_2_ = *y*_+_*G*′(*x*_+_) *v*_1_, so *v*_1_ and *v*_2_ have opposite signs. One branch, *W*_1_, therefore enters the set *S* = {*x*_+_ *< x* ≤*K*, 0 *< y < y*_+_}. In *S* we have *G <* 0, and *y* decreases. On the side *x* = *x*_+_, 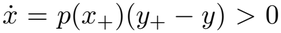, and on *x* = *K*, 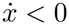. Hence *S* is positively invariant. Along *W*_1_, *y* remains below a value smaller than *y*_+_ and *x* remains above *x*_+_ *> x*_*−*_, so *W*_1_ tends neither to *E*_+_ nor to *E*_*−*_. By the first step it tends to (*K*, 0). Let *W*_2_ be the other branch.

#### Separation of the basins

Let *B*_*−*_ and *B*_*K*_ be the basins of *E*_*−*_ and (*K*, 0) in Ω, and let *W*^*s*^ be the stable manifold of *E*_+_ in Ω. By the first step, Ω is the disjoint union of *B*_*−*_, *B*_*K*_ and *W*^*s*^. The two basins are non-empty and open in Ω, because the two equilibria are asymptotically stable and solutions depend continuously on the initial state. As Ω is connected, *B*_*−*_ has a boundary point *z* in Ω. This point belongs to neither basin, so *z* ∈ *W*^*s*^. The solution through *z* consists of boundary points of *B*_*−*_ and tends to *E*_+_. There are therefore points of *B*_*−*_ arbitrarily close to *E*_+_.

Near the saddle, a solution that starts off *W*^*s*^ leaves close to *W*_1_ if it starts on one side of *W*^*s*^, and close to *W*_2_ if it starts on the other (Hartman–Grobman theorem). Since *B*_*K*_ is open and contains *W*_1_, solutions on the first side, close enough to *E*_+_, belong to *B*_*K*_. If *W*_2_ also tended to (*K*, 0), the same would hold on the second side, and no point of *B*_*−*_ would be close to *E*_+_, a contradiction. Nor can *W*_2_ return to *E*_+_, since this would be a homoclinic loop. Hence *W*_2_ tends to *E*_*−*_, and the second side belongs to *B*_*−*_.

Close to *E*_+_, therefore, the two sides of *W*^*s*^ belong to different basins. The flow carries this property along the whole of *W*^*s*^, because the map that takes initial states to their positions at time *t* is a local diffeomorphism, and *W*^*s*^ can meet the line *x* = *K* only transversally, as 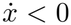 there. Every point of *W*^*s*^ is thus a boundary point of both basins. Conversely, a boundary point of either basin in Ω belongs to neither of them, and so belongs to *W*^*s*^. In Ω, *∂B*_*−*_ = *∂B*_*K*_ = *W*^*s*^. As a smooth curve, *W*^*s*^ has zero area, and almost every initial state in Ω leads to *E*_*−*_ or to (*K*, 0).

##### Proposition A2

**(local bifurcations)**. *In Model B with d >* −1, *take r as the parameter, varied through γ. (a) If* −1 *< d <* −1/2, *a saddle-node bifurcation occurs at E*^*\**^ *when r* = −1/(4*d*). *(b) If d* ≠ −1/2, *a transcritical bifurcation occurs at* (*K*, 0) *when r* = 1 + *d*.

*Proof*. We verify the conditions of Sotomayor’s theorem (Perko, 2001). Let *f* be the right-hand side of Eq. (9), and let *v* and *w* satisfy *Jv* = 0 and *wJ* = 0. In both cases the second row of *J* is zero, so *w* = (0, 1) and only the second component *f*_2_ = *yG*(*x*) matters, with *∂f*_2_/*∂r* = −*δKy*.

a. At *E*^*\**^, *G* = *G*′ = 0 and *G*″ = 2*δd*/*K*. The first row of *J* is (*p*(*x*^*\**^)*h*′(*x*^*\**^), −*p*(*x*^*\**^)). The eigenvalues are 0 (simple) and *p*(*x*^*\**^)*h*′(*x*^*\**^) = −2*αu*^*\**^(1 + *d*) *<* 0. With *v* = (1, *h*′(*x*^*\**^))^*T*^,

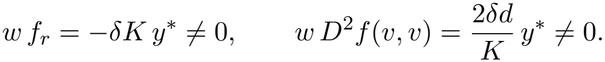 These are the conditions for a saddle-node, with two equilibria for *r <* −1/(4*d*) and none in the neighbourhood for *r >* −1/(4*d*). If *d* is varied instead of *r, w f*_*d*_ = *δK* (*u*^*\**^)^2^ *y*^*\**^ ≠ 0, and the crossing is again transversal.
b. The point (*K*, 0) is an equilibrium for every *r*. At *r* = 1 + *d* the first row of *J* is (−*α*, −*βK*(1 + *d*)), and the eigenvalues are −*α* and zero. With *v* = (−*βK*(1 + *d*)/*α*, 1)^*T*^,

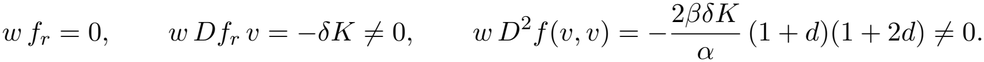

These are the conditions for a transcritical bifurcation. The point (*K*, 0) is a saddle for *r <* 1 + *d* and asymptotically stable for *r >* 1 + *d*. If *d >* −1/2, the equilibrium that crosses it is *E*_*−*_, which lies in Ω and is stable for *r <* 1 + *d*. If *d <* −1/2, it is *E*_+_, which lies in Ω and is a saddle for *r >* 1 + *d*. At *d* = −1/2 and *r* = 1/2 the last coefficient in (b) vanishes, and so does *y*^*\**^ in (a). This point is degenerate and is not covered by the proposition.

*Proof of Proposition 2*. With *d* = −1, *G* = *δK*(*u*(1 − *u*) − *r*) is positive between *u*_*−*_ and *u*_+_ and negative outside. By the calculation in Eq. (11), 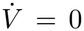. Let 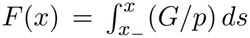 *ds* and *Q*(*y*) = *y* −*b*− *b* ln(*y*/*b*), with *b* = *α*/*β*. On (0, *x*_+_], *F* decreases from +∞ to 0 at *x*_*−*_ and increases to *F* (*x*_+_). For 0 *< c < F* (*x*_+_), the level *F* + *Q* = *c* in *x < x*_+_ is a simple closed curve without equilibria, and hence a periodic orbit. For *c* = *F* (*x*_+_) the curve contains a single equilibrium, *E*_+_, and is a homoclinic orbit. In Ω^*◦*^, outside the closure of ℬ, there are no equilibria or periodic orbits, since every periodic orbit must enclose equilibria of total index 1 and cannot cross the homoclinic orbit. Solutions are bounded by Eq. (16). As *V* is constant on each solution and takes the value *F* (*x*_+_) only on the homoclinic orbit and on the manifolds of *E*_+_, no other solution accumulates on that orbit. The point (*K*, 0) has eigenvalues −*α* and −*γ* and is asymptotically stable, and (0, 0) is a saddle with stable manifold *x* = 0. By Poincaré–Bendixson, a solution that does not converge to *E*_+_ has a limit point on the boundary. On *x* = *K*, and on *y* = 0 with *x >* 0, the flow leads to (*K*, 0), and the solution converges to that point. A limit point on *x* = 0 leads to the same conclusion, by the argument of case (c) of Lemma A1, which uses only *G*(0) *<* 0. If *r >* 1/4, *G <* 0 on (0, *K*), and then *y* →0 and *x*→ *K* as in Theorem 2.

## B Glossary

## C Supplementary material

The supplementary material contains: (S1) the program that checks the identities, the theorems in random members of the family and the classification of Model B; (S2) the program of the identification study and the table with the 10,000 replicates; (S3) the program of the fits to the experimental series and the table of parameters and errors; (S4) the program that draws Figures 1 to 6; (S5) the program and data of the fertiliser trials, with the tables of fits, likelihood profiles, cross-validation and robustness checks; (S6) and (S7) the programs of the preliminary survey of herbicide mixtures, grassland, barley with mustard and intercrops; (S8) the program that draws Figure 7. A README file describes the columns of the tables and how to run each program.

The data used by S6 and S7 are not copied, because of their size or licence. The herbicide data are in the R package drcData (data sets glymet, acidiq and mecter), the grassland data in DImodels (Switzerland), the barley and mustard data in agridat (streibig.competition), and the intercrop data at https://zenodo.org/records/14160885.

## Notes

### Competing Interest Statement

The authors have declared no competing interest.

